# Capturing and Controlling for Variation in Nutritional Ecology

**DOI:** 10.64898/2026.12.22.775971

**Authors:** C. Ruth Archer, John Hunt, Enrique del Castillo

## Abstract

Nutrition affects all aspects of biology; it connects individual physiology, life-history and behaviour with ecosystem structure and function. The Geometric Framework of Nutrition (GFN) is a dietary manipulation technique that lets us explore these connections, and it has advanced our understanding of organismal nutrition significantly. The GFN has shown that there is considerable intraspecific variation in how macronutrients affect fitness and in how individuals regulate their nutrition. This biological variation is of course, accompanied by the error inherent in any experimental work. In the GFN literature however, variation is not always quantified or controlled for. For example, peaks in nutritional space are often defined by visual inspection of contour plots alone, which can provide a false sense of certainty about peak location or breadth. These pitfalls can be avoided by calculating confidence regions on the peak location. We present methods to compare variation in nutrient landscapes, quantify confidence regions around peaks in nutrient landscapes and around Regulated Intake Points in choice experiments. We suggest statistical modeling and experimental design strategies to achieve this in traditional 2-nutrient experiments and in higher-order nutritional space. Throughout, we provide R code to help researchers better grasp variation in GFN data, however complex the nutritional space they are exploring.

## 1. Introduction

The Geometric Framework of Nutrition (GFN) [1] has allowed us to tackle diverse research questions. It has revealed how nutrients constrain life-histories [2] and influence sexual selection [3]. The GFN helps us characterize species’ nutritional niches [4] and predict their capacity to spread into new habitats [5], as well as offering new perspectives on the health of humans [6] and livestock [7]. One clear theme emerging from GFN research, is that there is often considerable intraspecific variation in how nutrients affect phenotype, and in how individuals regulate their dietary intake.

Intraspecific variation in dietary intake is important, mediating resource competition between members of the same species for example [8]. In ecology this variation has often been attributed to functional constraints (e.g. how body size affects prey handling) [9]. The GFN has identified additional reasons why dietary demands may diverge within species. Crucially, members of the same species do not always maximise their fitness by consuming the same nutrient blends. This can be because specific traits have different dietary optima and not all individuals are under selection to optimise expression of the same trait. In honeybees (*Apis mellifera*) for example, the low protein or amino acid, high carbohydrate diets that improve adult survival [10], are associated with poor larval development [11]. Thus, the nutrient requirements of juvenile and adult bees differ. Similarly, diets that help female insects maximise egg laying seldom overlap with diets that help males attract mates [e.g. 12,13]. Accordingly, males and females often elevate their reproductive performance by eating different foods.

Differences in individual condition and environment can also create intraspecific variation in dietary optima within demographic groups [14]. In female vinegar flies (*Drosophila melanogaster*) for example, nutrient regulation shifts following mating [15], likely because the nutrients that promote fecundity differ from those that promote survival [13]. Dietary demands may be altered by exposure to pathogens [16], toxins [17] or predators [18]. Such environmental influences may explain why nutritional needs can vary through space (e.g. across longitudinal gradients) [19] and time (e.g. across generations) [20]. At a still finer-scale, genotype fitness ranks can change depending on diet (i.e. there are genotype x diet interactions) [17] and this can create rugged nutrient landscapes with substantial variation around peaks and troughs. Not surprisingly given this intraspecific variation in nutritional needs, individuals free to regulate their dietary intake may improve their fitness by consuming a diet that meets their specific requirements [14,21]. Accordingly, variation in dietary optima can be mirrored by variation in how individuals regulate their nutrition.

Understanding intraspecific variation in dietary optima is ecologically informative, while characterising variation in nutrient regulation helps us understand the evolution of dietary intake and the constraints acting upon it. But in the GFN, as in biology more generally [22], this intraspecific variation is sometimes overlooked.

Biological variation is, of course, accompanied by the other less interesting kind of variation. Differences in experiment timing (e.g. blocks), diet batches or observers can all introduce error into data. Careful experimental designs where replication is large and replicates are randomly allocated to treatments and blocks, coupled with tightly controlled environmental conditions reduce this error and the risk that it introduces systematic biases into data. But ultimately, science is full of error and everything we measure has error in it. If this is ignored, residual experimental error can obscure trends or distort them [23]. Failing to partition experimental variation from intraspecific variation can also create confusing results; a broad peak in a fitness landscape for example could be driven by interspecific variation, or instead by experimental noise. In the GFN however, experimental noise is not always well quantified or controlled for. Conclusions about the location and breadth of peaks in dietary space, whether peaks overlap or not, or whether animals feed towards one peak or another, are often made on the basis of visual inspection of nutrient landscapes alone. This can foster misleading conclusions.

This article presents strategies to quantify and control for variation in the no-choice and choice trials (Figure S1) that are central to the GFN, in both simple and complex multi-dimensional nutritional space. Some methods we discuss are old and borrowed (e.g. from quantitative genetics) [24], while others are new. Crucially, these options are not the only viable methods for quantifying or accounting for variation in GFN data, but we believe that collectively they comprise a useful tool-kit for GFN users. We first focus on traditional approaches for analysing “no-choice” data, where nutritional landscapes are treated like fitness landscapes in quantitative genetics. We discuss how to analyse these landscapes and compare them, identify peaks or valleys upon them and crucially, calculate confidence regions around these features. We also consider how to best calculate confidence regions around choice trial data to determine how tightly organisms regulate their nutritional intake. We then move away from traditional GFN analytical methods, and towards alternative tools that may be better suited to analysing rugged or multivariate nutritional landscapes. Some of these methods have already been adopted in this context (e.g. GAMS), while others have been applied rarely (e.g. canonical analyses) or never before (e.g. ridge analyses). We highlight a type of experimental design that has been advocated for, but not adopted in nutritional ecology: space-filling designs. In the supplement we present worked examples and R functions to support analyses.

We do not discuss compositional models resulting from classic mixture experiments, where proportions of nutrients are ingested are analysed, rather than the amounts consumed. We would like point readers towards abundant literature in both mixture experimental designs and compositional data analysis that describe designs and methods that may be utilized in this case [25–27].

## 2. Quantifying how macronutrient intake affects fitness-related traits

### 2.1. Multivariate response-surface approach

A statistical framework was ready to be applied to the earliest nutritional landscapes (nutritional landscapes for fitness - Figure S1 and S2). Specifically, the Lande & Arnold [24] response-surface approach for estimating linear and nonlinear selection gradients for correlated phenotypic traits. This method was developed to analyze fitness landscapes more generally, and its key strength is that it yields selection coefficients. These are standardized coefficients that characterize the strength (i.e. coefficient slope), direction (positive, negative) and nature (linear, disruptive, stabilizing [28]) of selection. The Lande and Arnold [24] method therefore has a framework for interpretation grounded firmly in evolutionary theory. However, this method is based on linear models, which may be unable to adequately describe nutrient landscapes with complex topography, in which case, alternative models that can take more varied and flexible surface shapes (e.g. GAMS, or, as we propose, Gaussian Processes) may be preferable. We return to these later.

The Lande Arnold approach is hierarchical. First, a linear regression model is used to estimate linear selection gradients for each of the terms of interest (e.g. protein and carbohydrate). Next, a second-order polynomial regression model is fit to estimate nonlinear selection gradients (e.g. quadratic, correlational) for each of the focal nutrients. The resulting selection gradients describe surface topography [24,29].

Linear (directional) selection gradients indicate whether selection favors an increase or decrease in the mean value of a phenotypic trait and therefore describe the average slope of the fitness surface. Linear selection should drive the population mean phenotype to evolve towards a higher point on the fitness surface [28]. Quadratic selection gradients measure nonlinear selection targeting phenotypic trait variance. There are two main forms. Stabilizing selection favors the average phenotype in the population and selects against extreme phenotypes [28]. This results in a concave fitness surface with a well-defined peak (or optimum). In contrast, disruptive selection favors extreme phenotypes in the population (i.e. selects against the average phenotype), resulting in a convex fitness surface with a well-defined valley (or trough) [28]. Correlational selection favors specific combinations of phenotypic traits and therefore, targets the covariance between them. Correlational selection can favor an increase or decrease in both traits (i.e. a positive correlational coefficient) producing a fitness surface with a diagonal ridge, or an increase in one trait and a decrease in the other (i.e. a negative correlational coefficient) producing a saddle-shaped surface.

Nutritional landscapes are fitness landscapes for nutrients where traits of interest are related to nutrient intake and so the parallels are clear. Linear nutritional coefficients reveal the direct effects of each nutrient on traits of interest, whereas the quadratic nutritional coefficients capture peaks and valleys in nutritional landscapes. Correlational nutritional coefficients characterize how interactions between nutrients influence focal traits. To reiterate then, not only then does this approach provide a statistical framework for analysing nutrient landscapes, but one that can be related to selection.

### 2.2. Standardization of nutrient intake and response traits

Before estimating selection gradients, measures of absolute fitness (e.g. fecundity) should be converted to relative fitness. This is because although fitness is typically measured in absolute terms (e.g. mating = 1, no mating = 0), evolution occurs through differences in relative fitness [24]. Relative fitness (*ω*) for each experimental individual can be calculated by dividing their absolute fitness (*W*) by the mean absolute fitness of the population 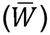 as 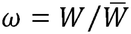.

Often response traits used in the GFN are not absolute fitness measures, but diverse phenotypic traits that are measured in different units or scales (e.g. height, weight). If the aim of analyses is to generate coefficients that can be compared between these traits, they should be standardised. This can be achieved via a *Z*- standardization so that each phenotypic trait has a mean of zero (*μ* = 0) and standard deviation of one (*σ* = 1). A *Z*-standardized value for each individual phenotypic trait value (*X*_*i*_) can be calculated as *Z*_*i*_ = (*X*_*i*_ − *μ*)/*σ*. Making fitness traits relative and standardizing phenotypes more generally is necessary because selection gradients are scale dependent [30]. Thus, standardisation allows comparison of selection gradients estimated for different phenotypic traits and measures of fitness [e.g. 31].

While relative fitness is seldom used as the response variable in nutrient landscapes, the nutritional coefficients derived from hierarchical multiple regression still reflect the scale of the underlying variables. Additionally, macronutrient intake is often highly variable; for example, decorated crickets (*Gryllodes sigillatus*) consume ∼1.4 times more carbohydrates than protein in no-choice experiments [32]. Accordingly, there is a need to standardize response variables and nutrient intake on nutritional landscapes, especially when the aim is to compare nutritional effects for different traits, across the sexes or between different species. The need for standardization also applies if dietary consumption is plotted as the response variable on a nutritional landscape against macronutrient concentration to examine compensatory feeding [33].

Standardization has additional benefits for model fitting; standardization of the regressors in a linear model can reduce multicollinearity and makes the matrix computations numerically more stable, without altering key test statistics (e.g. the R^2^ statistic, or *p*-values of the significance of the “slopes”). However, model outputs are in units of standard deviations, which is both study specific and not as intuitive or nutritionally informative as analyses of raw data where outputs are in units of grams or energy. For this reason, raw (unstandardized) data should be made available alongside standardized coefficient model outputs should others wish to use alternate analytical approaches, particularly in comparative studies.

### 2.3. Visualizing Nutritional Landscapes

Just as an approach was available to analyze the earliest nutrient landscapes, a method also existed to visualize them: thin-plate splines (TPS) [34]. TPS are a nonparametric, spline-based technique for data smoothing and interpolation [34] that provide a more flexible fit of nutritional landscapes than quadratic regression models [29].

Nutrient landscapes are easily fitted using the *Tps* function in the R *fields* package [35] but how “rugged” TPS landscapes appear depends on the smoothing value (λ) used to create them [36]. A common method to specify λ is to minimize the Generalized Cross-Validation scores [37], which is the default in function *Tps*. Manuscripts need to report how λ is selected so that plots can be recreated from underlying data. This is especially true if researchers select their own λ values, perhaps choosing a single λ value for multiple traits to facilitate comparison between them [38].

### 2.4. Estimating the location of a nutritional optimum and its confidence region

While TPS are excellent visualization tools, contour plots do not provide any assessment of the variability of the fitted functions. Yet GFN studies frequently use TPS contour plots to locate response peaks [2,39–41]. Given inevitable measurement error, a confidence region (CR) on the location of the optimal nutrients should be computed, to determine location uncertainty.

Typically, second order regression models have been used to locate the optimum of a response surface (e.g. a nutritional landscape) and to estimate its CR [42–44]. This approach assumes that residuals are normally distributed and that the optimum is best located by a quadratic approximation [44], assumptions seldom met with nutrient intake or life-history trait data. To overcome these issues, the *OptimaRegion* R package [45] uses bootstrap methods that are not reliant on a normal distribution and can use TPS models as an alternative to regression. This package estimates the CR on the global optimum for the response trait on the nutritional landscape for regression models (linear, quadratic, and cubic polynomials with < five nutrients) or TPS models (< two nutrients). The boundaries of these regions are computed via the convex hull of the bootstrapped optima and have a polygonal form, which sometimes can result in overestimation of the CR area. For the case of two nutrients, the supplementary materials include a function (*plot2DconfReg*) that calls *OptimaRegion* but returns a smoother CR boundary drawn based on the method by Hu & Yang [46]. This does not rely on convex hulls and provides better coverage than other distribution-free methods.

Other methods aiming to locate peaks in nutrient landscapes compare different “off-the-shelf” statistical models [47,48]. This approach finds the area of the experimental region where the maximum is located for each type of model by searching for higher values of each fitted model. We recommend against this, because the obtained regions have no statistical guarantee of “confidence” (if frequentist) or “credibility” (if Bayesian). In contrast, the statistical theory behind our *OptimaRegion* package provides a guarantee that the computed region has approximately the advertised confidence level [45].

Few GFN studies have however, formally estimated the locations of the nutritional optima and associated CRs. This may be because CRs around nutritional optima are often large [32,49,50]. Indeed, for a given confidence level, the area of the CR depends on (1) the goodness of fit of the regression model, which partially depends on inherent noise, and (2) how “flat” the true underlying mean response is around the optimum, with flat areas resulting in larger CRs [43,44,51]. A large CR implies high uncertainty in the location of the nutritional optima and needs to be reported. This is particularly true because visual inspection of nutrient landscapes via TPS contour plots can give a misleading picture of the certainty with which the location of the peak response has been obtained. For example, looking at nutritional landscape for lifespan in female decorated crickets (*G. sigillatus*) suggests an optimum of 1_P_:7_C_ for this trait. Formal analysis (via bootstrapping using *OptimaRegion*) gave a point estimate of the optimum at 1_P_:5.21_C_ [49] but with a considerable 95% CR area, implying large uncertainty in the peak location (Figure S2).

## 3. Comparing nutritional landscapes

There are many reasons to compare nutritional landscapes, not least to examine trade-offs between life-history traits. Classic life-history theory argues that because resources are limited, increased resource investment in one trait necessitates reduced investment in another [52]. Organisms are thus unable to maximise all traits simultaneously and must balance investment into different traits [52]. The GFN offers a slightly different way of thinking about nutrient-based life-history trade-offs: when nutritional optima for two traits occupy non-overlapping regions in nutritional space, it is impossible for an organism to consume a diet that allows both traits to be maximized, leading to an obligate dietary mediated trade-off.

Traditionally, obligate dietary mediated trade-offs were inferred by visual inspection of nutrient landscapes for different traits [2,12,39,41]. Yet without knowing the variation in the locations of respective optima, it is difficult to determine how divergent they are, and thus quantify the severity of trade-offs between them. Rapkin et al., [32] formalized a three-step method to identify and quantify nutrient space-based trade-offs using the GFN.

1. Estimate linear and nonlinear effects of macronutrients on both traits using standardised data.
2. When optima are formally identified for different traits (i.e. all eigenvalues of quadratic coefficients matrix are significantly negative, indicating a point of maximum response), the optima and their associated CRs need to be located in nutritional space.
3. Nutritional landscapes for traits potentially involved in a trade-off must be compared formally and the magnitude of any differences between them quantified.

A sequential model-building approach provides a well-established protocol for achieving this third step [53], although this approach is limited because it only compares the sign and magnitude of the regression coefficients. It is therefore possible that two life-history traits show different linear and/or nonlinear regression coefficients, but their optima still occupy the same region in nutrient space.

The simplest way to show that the optima for two life-history traits occupy different regions in nutrient space is to visually compare the CRs for their optima. Nonoverlapping 95% CRs provide clear evidence that the optima are located in different regions. However, the reverse argument is not always true: overlapping 95% CRs do not always mean that there is no difference in the location of the two optima. Under these conditions, it is important to quantify the magnitude of any divergence in the location of the nutritional optima. To do this, two additional measures have been proposed: the angle between the linear nutritional vectors and the Euclidean distance between the nutritional optima [32,48,50]. A worked example of these approaches is presented in the supplement (Text S1).

### 3.1. Quantifying the angle (θ) between the linear nutritional vectors

Assume we fit quadratic regression models for two different life-history traits, *Y*_1_ and *Y*_2_, each a function of *k* nutrients:

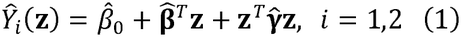

where **z**^*T*^ = (*z*_1_, *z*_2_, …, *z*_*k*_) is the vector of nutrients. The angle (*θ*) between two vectors, each pointing from the origin (0,0) towards the direction of the optimum for each trait in two nutrients, 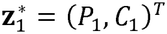 and 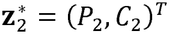, provides a measure of the nutrient space-based life-history trade-off. Morimoto and Lihoreau [48] suggest computing *θ* using:

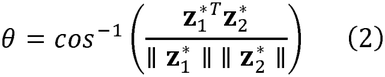

(here ‖⋅‖ denotes the euclidean or *L*_2_ norm) where the locations of the optima in nutritional space were obtained using *OptimaRegion* [45].

When computing *θ* it is important to assess its uncertainty, which can be considerable given that it depends on the peaks of two fitted quadratic regression models, which are only approximations of the nutritional landscapes. The angle can alternatively be computed based on the peaks of TPS models instead of quadratic regression models. Archer et al. [50] provides a simple R script (supplement - *CRAngle*.*R*) to compute a confidence interval for *θ* using bootstrapping.

### 3.2. Quantifying the Euclidean distance (d) between nutritional optima

A second measure of nutrient space-based trade-offs is the Euclidean distance (*d*) between two optima in nutritional space [32]:

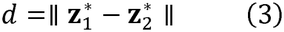

An alternate approach to compute *d* was proposed by Morimoto and Lihoreau [48]. If ***p***_1_ = (*P*_1_, *C*_1_)^*T*^ and ***p***_2_ = (*P*_2_, *C*_2_)^*T*^ are the location of the optima for the two life-history traits (obtained using the *OptimaRegion* package), it was suggested that *d* could be estimated from the angle between their peaks, *θ*, using the “law of cosines” expression:

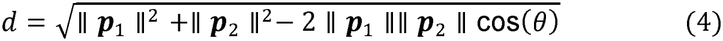

While mathematically correct, estimating *d* this way is inefficient, and can generate bias in the estimate. *d* is a deterministic function of the coordinates of the optima locations; any estimator that first compresses coordinates to an extra statistic, the angle, and then reconstructs distances discards or reweighs information. In other words, the estimated coordinates (*P, C*) of the optima are *sufficient statistics* to estimate the distance between peaks *d* and it is not a good idea using the law of cosines estimator.

Rapkin et al. [32] also recommend computing a confidence interval on the mean or median of *d* (calculated from (3)), given that its estimate also depends on the two fitted regression models in (1). The *CRcompare* function in the *OptimaRegion* package does this.

### 3.3. Interpreting θ and d and comparing across studies

Larger values of *θ* and *d* indicate a greater separation of the optima in nutrient space and therefore a stronger nutrient space-based life-history trade-off compared to smaller values of *θ* and *d* [32]. Rapkin et al. [32] (Appendix B) provide an analytical solution showing that an increase in *θ* and *d* results in a stronger negative covariance between the two life-history traits being examined. When the nutritional optima for two life-history traits are located on similar isocaloric lines, estimates of *θ* and *d* will be closely aligned: a larger *θ* will be associated with a longer *d* [32]. However, when these nutritional optima are located on different isocaloric lines, *θ* may underestimate the true magnitude of divergence in the optima, and *d* will provide a better measure of this difference. In such cases, Morimoto & Lihoreau [48] propose an alternate approach: the vector of position approach. Rather than using *d*, the authors recommended comparing the hypotenuse (distance) from the origin to each optima location (*h*_1_ and *h*_2 _). For proper conclusions in the presence of considerable variability in the data however, any point estimates on the distance |*h*_1_ −*h*_2_| should be accompanied by a confidence interval for its mean or median; this can be obtained via bootstrapping (as shown for *θ* and *d*).

While the maximum *θ* between optima is always 180°, the maximum *d* will depend on the nutritional space covered in a particular experiment. Accordingly, Rapkin et al., [32] recommended using the highest intakes of nutrients on the two most extreme nutrient rail in equation (3) to calculate the maximum *d*. This approach does not work well when comparing trait optima between groups that consume different amounts (e.g. the sexes). In this case, the highest intakes of nutrients on the two most extreme nutrient rail for either group can be used. Morimoto & Lihoreau [48] provide a way to standardize the coordinates of the vector in their vector of position approach to facilitate direct comparison across levels of biological organization (i.e. sexes, species).

## 4. Quantifying variation in macronutrient regulation under dietary choice

Determining how nutrient space-based life-history trade-offs are resolved can be achieved through choice-trials (Figure S1B). Active nutrient regulation is indicated by consistent intake of the same nutrient ratio – called a Regulated Intake Point (or RIP). The assumption here is that animals are attempting to self-select a nutrient blend that maximises their fitness (i.e. feed towards their Intake Target). While in theory, Intake Targets and RIPs should overlap, this may not be the case if an organism is unable to reach its Intake Target given available foods in a particular experiment [1,54,55]

RIPs are often calculated as the mean intake of macronutrients across multiple dietary choice pairs [21,40]. Mapping RIPs onto nutritional landscapes reveals the phenotypic consequences of intake strategies. Traditionally, differences in RIPs between treatment groups were examined using Analysis of Covariance (ANCOVA) that included treatment group as a main effect, the intake of nutrient 1 as a covariate, the interaction between treatment group and the intake of nutrient 1 and the intake of nutrient 2 as the response variable [32,41,49]. In this model, a difference in RIPs (i.e. the ratio of nutrient 1 to nutrient 2) across treatment groups is indicated by a significant interaction term. Multivariate Analysis of Covariance (MANCOVA) has also been used to analyze nutrient targets, where intake of nutrients 1 and 2 are the response variables and treatment as an exploratory variable [56,57]. This offers slightly different information; a significant treatment affect in analyses via MANCOVA suggests that the overall combination of nutrients 1 and 2 has changed, but not necessarily the relative amounts of each.

In an alternate approach, Camus et al. [15] used trigonometry to define the total quantity and ratio of nutrients consumed by individuals in choice trials. To do this, they plotted a vector starting from the origin in nutritional space (0,0), to the location of a RIP for an experimental replicate. The length of this vector can be calculated as 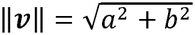, where *a* is the total consumption of nutrient 1 (on the *x*-axis) and *b* is the total consumption of nutrient 2 (on the *y*-axis) for each individual. The angle between this vector and the *x*-axis provides a measure of the ratio of nutrients consumed by each individual and equals *α* = cos^−1^ (*a*/∥ *v* ∥), with angles less than 45° indicating a preference for the nutrient on the *x*-axis, whereas angles greater than 45° indicating a preference for the nutrient on the *y*-axis. This provides a ready tool for quantifying how much particular treatment groups eat in an intake trial (vector length), and whether different treatments prioritise the same nutrient or not (i.e. are angles consistently above or below 45°?), and how much selected nutrient ratios diverge between groups.

Once values of ∥ *v* ∥ and *α* have been calculated for each individual in the choice trial, these parameters can be compared across treatment groups using Analysis of Variance (ANOVA) or Multivariate Analysis of Variance (MANOVA), depending on whether ∥ *v* ∥ and *α* are correlated. In both models, treatment group can be included as a main effect and ∥ *v* ∥ and *α* included as response variables. This is more powerful than the ANCOVA approach because detecting significant interaction terms requires higher statistical power than main effects. This is because interactions are usually smaller and subject to more noise than main effects. In a standard balanced design, such as a 2-way factorial ANOVA, detecting a significant interaction effect of the exact same size as a main effect requires roughly four times the sample size [58]. The capacity of this effect to influence experimental conclusions is shown with a simple example in the supplement (Text S3).

We have talked about the importance of calculating distribution-free CRs on the optima location in nutrient landscapes; these can also be calculated on the location of RIPs [59]. This is relevant because data from dietary choice studies are seldom normally distributed given the design of diet pairs. Code to achieve this is given in the supplement (*plot2DconfReg*). As nutrient intake is constrained to non-negative values, it is likely that the mean and variance of these values will be positively correlated. Consequently, we recommend dividing the area of the CR for the RIP by the median total nutrient intake to facilitate comparison across treatment groups with different RIPs [59].

## 5. Suggested approaches for analysing complex GFN data

We have discussed standard approaches in the GFN statistical tool-kit, and means of better quantifying variance when applying these tools. Looking forward, are these the best methods available or are there alternatives that can better overcome the existing challenges in GFN data analyses? One long-standing challenge in analyzing GFN data, is how to tackle rugged nutritional landscapes. A rugged landscape is uneven, containing multiple localized peaks (maxima) and valleys (minima) rather than a single smooth, predictable curve. Existing methods based on quadratic polynomial regression models struggle to adequately characterize a rugged terrain. Another emerging challenge is how to transition to a higher number of nutritional dimensions in empirical research. We have only just scratched the surface of the complex ways that different dietary components (e.g. macro and micronutrients, vitamins, minerals) can have direct and interactive effects on phenotype. We need to move beyond three dimensions (i.e. two nutrients) in nutritional space and this requires new methodological approaches.

### 5.1. Analyzing Rugged Landscapes

As outlined in section 3.3, nutritional landscapes are typically visualized using TPS; a flexible method that can reflect rugged landscapes. Quadratic regression models, such as those used by Lande & Arnold [24], cannot capture this complexity. Consequently, there is a mismatch between the flexible tools we use to visualize nutritional landscapes and the far less flexible models that we use to analyse them. What can we do to remedy this?

#### 5.1.1. Generalized Additive Models

One solution is to use Generalized Additive Models (GAMs). GAMs are a direct extension of Generalized Linear Models (GLMs). However, where a GLM relies on a strict linear combination of coefficients and predictors, a GAM replaces these rigid parameters with flexible, nonlinear smoothing functions. For example, Solon-Biet et al., [60] examined how protein (P), carbohydrate (C) and fat (F) intake affect cardiometabolic phenotype and lifespan in mice using a simple form of a GAM:

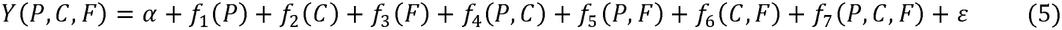

where each of the smoothing functions (“smooths”) *f* _*j*_ (*z*) is a TPS. This flexible and useful model can be fit in R (package mgcv) via penalized regression techniques, and requires a penalization coefficient for each smooth, found either by marginal likelihood or cross validation methods [61]. Model (5) separates main effects from interaction effects if in the interaction terms (*f*_*4*_ to *f*_*7*_) one uses the tensor product interaction function *ti*() in package mgcv in R (and one uses the smooth function *s()* in the main effect terms, *f*_*1*_ to *f*_*3*_). It is not recommended to add quadratic smooths to model (5) – e.g.,*f*(*P*^2^). These are essentially a nonlinear smooth of a single variable, and, if the model already contains a smooth of the same variable, e.g., *f*(*P*) =s(*P*), the smooth on the quadratic variable is redundant and poorly identifiable (i.e., *s(P*) is already capable of modeling nonlinear behavior, including quadratic behavior).

Two important features of these models aid interpretation. First, statistical tests of significance of each term (in the presence of the other model terms) are available, whose null hypothesis is 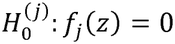. Second, the concept of estimated degrees of freedom (EDFs), which provides a measure of complexity, with larger EDFs implying *f*_*j*_(*z*) has a more complicated shape. However, GAMs, being nonparametric, are not directly compatible with the Lande & Arnold [24] approach. Whether this matters or not depends if you want to generate nutritional coefficients. Also, additive + pairwise-interaction models scale poorly if you need interactions for many variables. Nonlinear functions of many variables do not decompose to only a sum of smooths of the smallest subsets of variables, higher order interactions are needed. Therefore, the curse of dimensionality and interpretation limits make additive decompositions impractical for many variables. While this may become problematic if experiments involve multiple nutrients, GFN studies have used GAMS to examine three nutrients [62].

#### 5.1.2. Gaussian Process Models

An alternative for analyzing GFN data that is more flexible than a quadratic polynomial and permits comparison to the Lande & Arnold [24] method is the Gaussian Process (GP) model with a quadratic regression mean (sometimes called a “Universal Kriging” model [63]). A GP is a type of stochastic process whose realizations in a space of variables can generate different surfaces, providing the flexibility of being able to model a great variety of possible function shapes. Its use in modelling a response surface can be understood as the Bayesian estimation of the function that best describes the responses observed in the space of variables.

Widely used in Spatial Statistics [63], they can also be understood as a quadratic regression model that, instead of having independent normal errors, has mutually *dependent* (i.e. correlated) errors. In a GP model, error *ε*(**z**_1_) is usually more positively correlated with error *ε*(**z**_2_) the closer points **z**_1_ and **z**_2_ are. Different covariance functions or *kernels* can be used depending on the degree of smoothing of the resulting response surface, usually assuming the covariance is only a function of the distance *h* =‖ **z**_1_ − **z**_2_ ‖ (isotropic correlation). For instance, the gaussian covariance function cov(**z**_1_, **z**_2_) = exp(−*h*^2 ^/*τ*) provides very smooth realizations of this process, that depend on the *τ* parameter, estimated from data, which controls the strength (or “range”) of the correlation between points.

A useful model for GFN experiments is to assume the mean of the GP process is still a quadratic polynomial, permitting Lande & Arnold [24] style analyses:

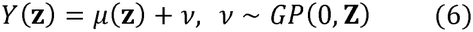

where **Σ** = [cov(**z**_*i*_, **z**_*j*_)]_*ij*_ is a *n* × *n* matrix of covariances between all pairs of observations, and:

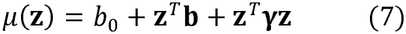

Features in the shape of a response surface that the quadratic mean *μ*(**z**) cannot capture are modeled by the correlation structure of the residual *v* GP. This will improve the fit of the model over a quadratic regression model with uncorrelated errors, since the best linear unbiased predictor at a new point **z**_0_ is given by the best estimate of the mean plus a term that depends on the covariance between the response at all pairs of points:

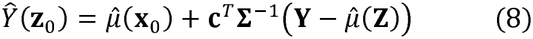

where **Z** is the matrix of all *n* points and **Y** is a vector with the *n* observed fitness responses. 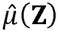 is the estimated mean fitness at each of the *n* observations. Vector **c** contains the covariances between the *n* observations at points in **Z** and the point **z**_0_ that we wish to predict. The second term can be expressed as a weighted sum of basis functions that depend on the covariance function used, in close connection to what smoothing splines do. Hence this model approximates the peak of the response variable with a quadratic polynomial and smoothes the data if this is not a good approximation.

We illustrate this approach by fitting a GP model to the relationship between protein (P) and carbohydrate (C) intake on male decorated cricket (*G. sigillatus*) lifespan (data from) using the *fitGP* function provided in the supplement. The fitted mean model is 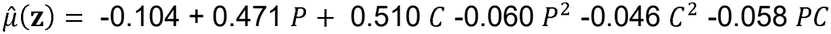, where *P* and *C* are standardized and the response variable is mean standardized male lifespan. Although the coefficients differ in magnitude, this GP model yields similar results to the quadratic model advocated by Lande & Arnold: *y* = −0.34 + 0.23*P* + 0.37*C* − 0.26*P*^2^ − 0.13*C*^2^ − 0.22 *PC*. The prediction surface provided by the fitted GP is shown in Figure S3.

### 5.2. Transitioning to a higher number of nutritional dimensions

#### 5.2.1. Optimal experimental design

The first challenge to exploring higher-order nutritional space is how we design experiments and collect data using no-choice trials to create nutritional landscapes. No-choice trials typically involve feeding individuals diets positioned along linear “rails” in nutritional space (solid lines originating at 0,0; Figure S1A). Diets along each nutrient rail have a fixed P:C ratio and are typically distributed along isocaloric lines across different nutrient rails (dashed lines, Figure S1A). Diets on the same isocaloric lines have different P:C ratios but the same caloric content. Animals can eat more or less of a given diet but cannot feed between rails, and this creates gaps (and uncertainty) in nutritional data. Near the origin, gaps between rails are small but increase further along these fixed rails. Consequently, analyses of nutritional landscapes rely heavily on statistical extrapolation [64].

Morimoto [64] considered how to reduce this uncertainty for two-nutrient studies and suggested that the traditional GFN diet configuration (diets distributed along rails) did not perform as well as alternatives (e.g. hexagonal / square grids / random array), particularly when characterizing the shape of the peak on the nutritional landscape and when there are interactions between focal nutrients. When we move into higher nutritional space, how can researchers balance the trade-off between the number of diets (and organisms / diet) and the costs associated with increasing sample sizes to examine a higher number of nutritional dimensions?

We propose one strategy for three-nutrient space: using a *space-filling* design where diets are distributed uniformly in nutrient space (i.e., simplex triangle) and one animal is allocated to each diet [65]. How much space is covered by this design should be informed by prior knowledge of the experimental system; that is, the design does not need to have extreme diets that are not biologically realistic or where some components equal zero. If all *q* components *x*_*i*_ have a lower bound *L*_*i*_ such that 0 ≤ *L*_*i*_ ≤ *x*_*i*_ ≤ 1, with 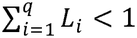, then, if diets must be such that 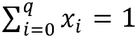, the experimental region is still a simplex (i.e., an equilateral triangle in *q*= 3 components) but extreme diets are avoided (see for instance [25]). We used simulations to show that – in agreement with Morimoto [64] – space filling designs can outperform the traditional GFN design based on nutritional rails in predictive power. As this improvement in predictive power increases with sample size (i.e. the number of new diets added to the design), exchanging the replication of animals on a given diet for a greater replication of diets (with fewer animals per diet) may be a better use of experimental effort.

#### 5.2.2. Visualizing nutritional landscapes in multidimensional space

Once we have solved the problem of gaining sufficient coverage of multidimensional nutritional space in no-choice trials, how can we best plot resulting data? In the case of three nutrients, TPS contour plots over pairs of nutrients have been used [60]. However, since the response surface is in a 4^th^ dimension, it is not easy to visualize how it behaves by looking only at an array of “shadows” (projections) over each pair of nutrients, a problem common to all such contour plots regardless of the response model. Mixture triangle approaches (i.e. equilateral and right-angled) can be used, where consumption or performance is plotted onto the relative proportions of three nutrients in a diet [66,67]. While mixture triangles have the advantage of showing how all three nutrients interact, this insight is gained at the expense of another key dimension: the amount of nutrients consumed. Thus, this approach is most useful where researchers have a strong *a priori* reason to believe that variation in nutrient ratios is more informative than variation in nutrient amounts, or where the latter cannot be easily measured (e.g. in the field [68]). In general however, given that both the ratio and amounts of nutrients ingested interact to affect phenotype, this can paint an incomplete picture. What is needed is a tool to visualize higher dimensional nutritional spaces in amount space, noting that most GFN experiments in the literature are *mixture amount* experimental designs [25,26], where the amount eaten of each diet by each animal is usually not controlled. For more on mixture-amount designs and analyses see [65].

One solution to visualizing an increasing number of dimensions is to further explore the nutritional landscape using Canonical Analysis [42,69]. In short, this approach measures the nonlinear curvature on latent axes from a rotation of gamma matrix (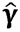) of quadratic and correlational coefficients (section 2.1). The main idea is that it is easier to interpret the fitted surface in the rotated components because it no longer contains correlational (interaction) terms. Given space constraints, we provide the mathematical foundations of Canonical Analysis in the supplement (Text S2), as well as R code to compute distribution-free *p*-values on all coefficients, including the eigenvalues, of the response model after Canonical Analysis. The advantage of this approach is that while the number of latent axes equals the number of nutrients being examined, not all latent axes will be statistically significant meaning fewer axes to interpret. However, it is now necessary to interpret the biological meaning of the eigenvectors that describe the latent axes (i.e. each axis consists of a linear combination of the original nutrients). Furthermore, it is possible that Canonical Analysis will locate a peak that is outside of the experimental region (a situation called a *rising ridge*), as shown in the example in Text S2. Importantly, the likelihood that a rising ridge will occur increases with the number of dimensions being examined.

A second technique for the analysis and visualization of response data for three or more nutrients is Ridge Analysis [69,70]. This approach is performed after fitting a quadratic regression model to the response variable (*Y*) of interest. It involves finding the location of the maximum response in nutritional space that is inside a sphere of a given radius. The radius increases, making the sphere “expand”, and different locations of the optima are collected as a series of optimization problems is conducted, one for each sphere. The end result is a path over which the locus of optimal points **z**^*^ (i.e, the location of the maxima) of the response surface moves as one constrains the search over spheres of increasing radius, starting from the origin.

Unlike Canonical Anaysis, this technique is particularly useful when the peak of a fitted response is a rising ridge or when the number of nutrients *k* is 3 or more, so that the behavior of the fitted response in higher dimensional nutritional space can be visualized. Ridge Analysis creates two plots indicating the movement of *Y*(**z**^*^) and **z**^*^ as the sphere radius varies. Importantly, these plots can be drawn irrespective of the number of nutrients, *k*.

The mathematical foundation of ridge analysis is explained in supplementary Text S4 and Figure S4 and an R function (*RidgeAnalysis*) to run Ridge Analyses and calculate associated confidence intervals is also provided. Here, we apply this method to data produced by Solon-Biet at al., [60]. The ridge plot (Figure S5A) indicates that log median lifespan of mice increases with higher intakes of carbohydrate and lower intakes of fat and protein. The 95% confidence bands displayed around the nutrient paths are shown as thin lines in the ridge plot and are much wider for fat and protein than for carbohydrate. Therefore, the effect (as measured by the thicker colored lines in the ridge plot) of fat and protein is not significant anywhere in nutritional space. The vertical dotted line represents the approximate boundary of the experimental region. All confidence bands diverge rapidly beyond this line, as the predictions shown are extrapolations beyond the experimental region. From the ridge plot, only the effect of carbohydrate is significant within the experimental region. This interpretation closely agrees with the GAM contour plots provided in Figure 1A in Solon-Biet et al., [60], which shows how median lifespan increases with the intake of carbohydrate but not the intake of protein and fat (and this also agrees with the smooth for carbohydrate intake (*f*(*C*)) being the only term significantly different than zero).

## 6. Conclusions

Different statistical response surface models have been proposed to model GFN data collected using different experimental designs. We have emphasized that any fitted model, and the quantities derived from them (e.g. the location of a peak in nutrition space, or the eigenvalues of a quadratic regression model) are subject to the same sample variability, and hence, uncertainty. Assessing this uncertainty is an integral part of analysis and should not be overlooked. Furthermore, as GFN experiments of higher dimensionality are conducted new challenges arise beyond capturing uncertainty, such as visualizing the experimental results, or using adequate experimental designs. We have reviewed a set of techniques and their R implementation to help address these challenges.

## Supporting information

OnlineSupplementaryInfo

## Acknowledgements and Funding Statement

JH was funded by the Australian Research Council (DP220103291). CRA by the German Research Council (DFG AR 1369/2-1).

## Notes

### Competing Interest Statement

The authors have declared no competing interest.

