## Supplementary material for "Capturing and Controlling for Variation in Nutritional Ecology": OnlineSupplementaryInfo

**Contents**

Figure S1. No-choice (A) and choice (B) experiments – design and definitions…………….3

Text S1. Comparing nutritional landscapes for male and female lifespan in decorated crickets……………………………………………………………………………………………………………4

Figure S2. Nutritional landscapes examining how protein and carbohydrate intake affect (A) female and (B) male decorated crickets’ (*G. sigillatus*) lifespan………………………………..5

Figure S3. A contour plot of male predicted lifetime response in *G. sigillatus* when fitting a Gaussian Process model with a quadratic mean…………………………………………………..6

Text S2: Canonical Analysis………………………………………………………………………………..7

Text S3. Analysis of RIPs – the improved power of the Camus and colleagues’ trigonometry approach………………………………………………………………………………………………………..9

Text S4: Ridge Analysis……………………………………………………………………………………..10

Figure S4. An example Ridge Analysis for two hypothetical traits…………………………….13

Figure S5. Ridge Analysis of the effects of protein (P), carbohydrate (C) and fat (F) intake on the log median lifespan of mice.	……………………………………………………………………14

R Functions…………………………………………………………………………………………………….15

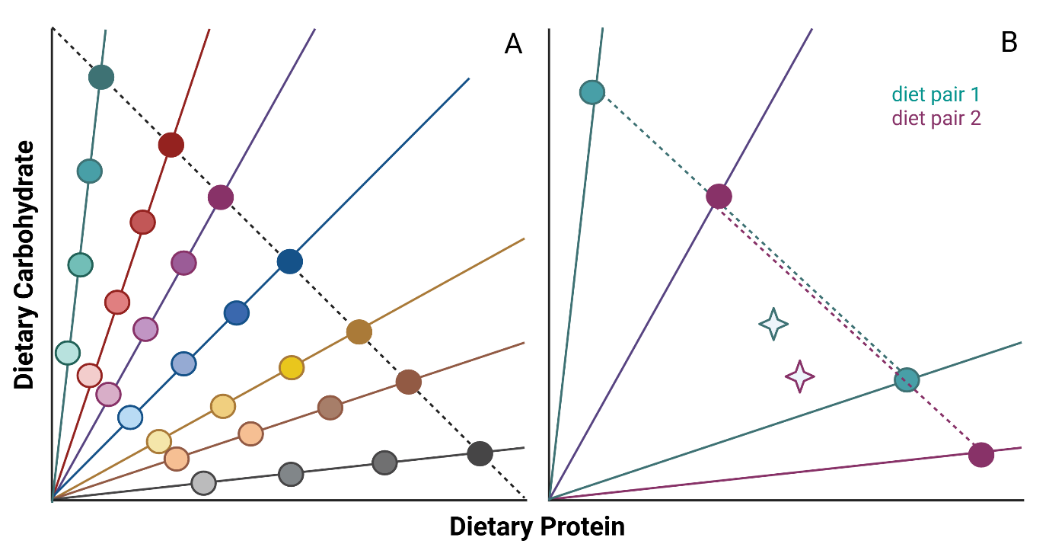

### **Figure S1. No-choice (A) and choice (B) experiments – design and definitions.**

**No-choice trials (A)**. Here, each diet is shown as a filled circle. Diets connected by a solid line of the same colour (i.e. a *nutrient rail*) contain equal nutrient ratios. Diets closer to the origin in *nutritional space* (i.e. the region bounded by the x and y axes in these figures) are diluted, such that they have a lower total nutritional value (i.e. protein + carbohydrate). This means that the diets connected by the diagonal dashed line have the same total nutrient content but vary in their nutrient ratio. This design is referred to in the main manuscript as an “*array*”. Each of these diets vary in focal macronutrients (e.g. protein and carbohydrate) but are identical in other regards (e.g. micronutrients, vitamins, minerals). Replicate animals are fed each of these diets and their intake quantified. Phenotype is plotted onto intake data to make a *nutrient landscape*, where peaks show macronutrient blends that are optimal for trait expression. Intake arrays can also be constructed that consider how individuals regulate their dietary intake when they are constrained to a single diet in the array, however these are not discussed further here. In **choice trials (B)**, individuals are given different diets that are each unbalanced (i.e. do not align with the individual optimum for fitness) and allowed to self-select their intake of each food. Diets should encompass trait optima in nutrient space such that animals can reach their target intake but when diet pairs are too extreme the regulatory challenge may be too great for consumers to meet. The ideal choice experiment therefore uses different pairs of unbalanced diets, each pair varying in their nutrient ratio and concentration but within ecologically relevant boundaries, to see if individuals consistently eat non-randomly towards a similar point in nutritional space. Active nutrient regulation is indicated by consistent intake of the same nutrient ratio – called a *Regulated Intake Point (or RIP)*. The assumption is that animals self-select a nutrient blend that maximises their fitness (the *Intake Target*). Intake Targets and RIPs may not always overlap due to, for example, organisms being unable to regulate from very disparate diet pairs to attain their optimum intake.

### **Text S1. Comparing nutritional landscapes for male and female lifespan in decorated crickets**

To illustrate approaches for formally comparing nutritional landscapes we provide an example comparing the effects of protein and carbohydrate intake on lifespan in male and female decorated crickets (*Gryllodes sigillatus*) (data from [1]). Multivariate response surface analysis shows significant linear and nonlinear effects of protein and carbohydrate intake on lifespan in sexes (see Table 1 in [1] for parameter estimates). In females, there is a linear increase in lifespan with carbohydrate intake, as well as a significant negative quadratic effect of carbohydrate intake and a negative correlational effect between protein and carbohydrate intake (Figure S2A). In males, there is a linear increase in lifespan with the intake of both macronutrients (although carbohydrates are twice as important), as well as a significant negative quadratic effect for the intake of both macronutrients (Figure S2B). The significant negative quadratic effects indicate the existence of nutritional optima for lifespan in both sexes, and we used the *OptRegionTps* function in the *OptimaRegion* package to locate these optima and the area of the 95% CRs. This showed that the optimal female lifespan (optimum = 1.52 mg/day of protein and 7.23 mg/day of carbohydrate; 1_P_:4.76_C_) required a higher relative intake of carbohydrates than optimal male lifespan (optimum = 1.96 mg/day of protein and 4.68 mg/day of carbohydrate; 1_P_:2.39_C_). Furthermore, the variability around these optima was much larger for females (11.48 mg/day^2^) than males (3.73 mg/day^2^). We also provide a new function *plot2dConfReg.R* (R Code below) which calls *OptimaRegion* functions to plot the 95% CR on the location of an optimum (or valley, if desired) for quadratic regression (specify CRType=1) or TPS models (CRType=2). In this example, we present the TPS option for female (Figure S2C) and male (Figure S2D) lifespan.

Not surprisingly, a sequential model-building approach [2] highlighted significant differences in the linear and quadratic (but not correlational) effects of macronutrient intake on lifespan in the sexes (see Table 2 in [1] for full details). In short, the difference in linear effects was driven by the fact that lifespan increased with protein intake in males but not in females and because the linear effect of carbohydrate intake on lifespan was stronger in females than males. The difference in quadratic effects occurred because there was an optimum for protein intake on lifespan in males but not females and because the optima in lifespan with carbohydrate intake is more clearly defined in females than males. We also used the *OptRegionQuad* and *CRcompare* functions in *OptimaRegion* to estimate $\theta$ and $d$ respectively, as well as their 95% confidence intervals (CIs). The mean $\theta$ was estimated as 55.29° (95% CIs: 39.80°, 61.07°), which is 30.72% of the maximum possible value of $\theta$ (at 180°). The median $d$ was estimated as 1.96 mg/day (95% CIs: 1.84 mg/day, 2.26 mg/day), which is 13.90% of maximum possible Euclidean distance (14.09 mg/day) based on our design of diets. Collectively, this illustrates that lifespan cannot be optimized at the same intake of macronutrients in the sexes. However, this divergence was not as great as observed for daily reproductive effort in this species, where $\theta$ and $d$ are 34.04% and 40.60% of maximum possible, respectively [1].

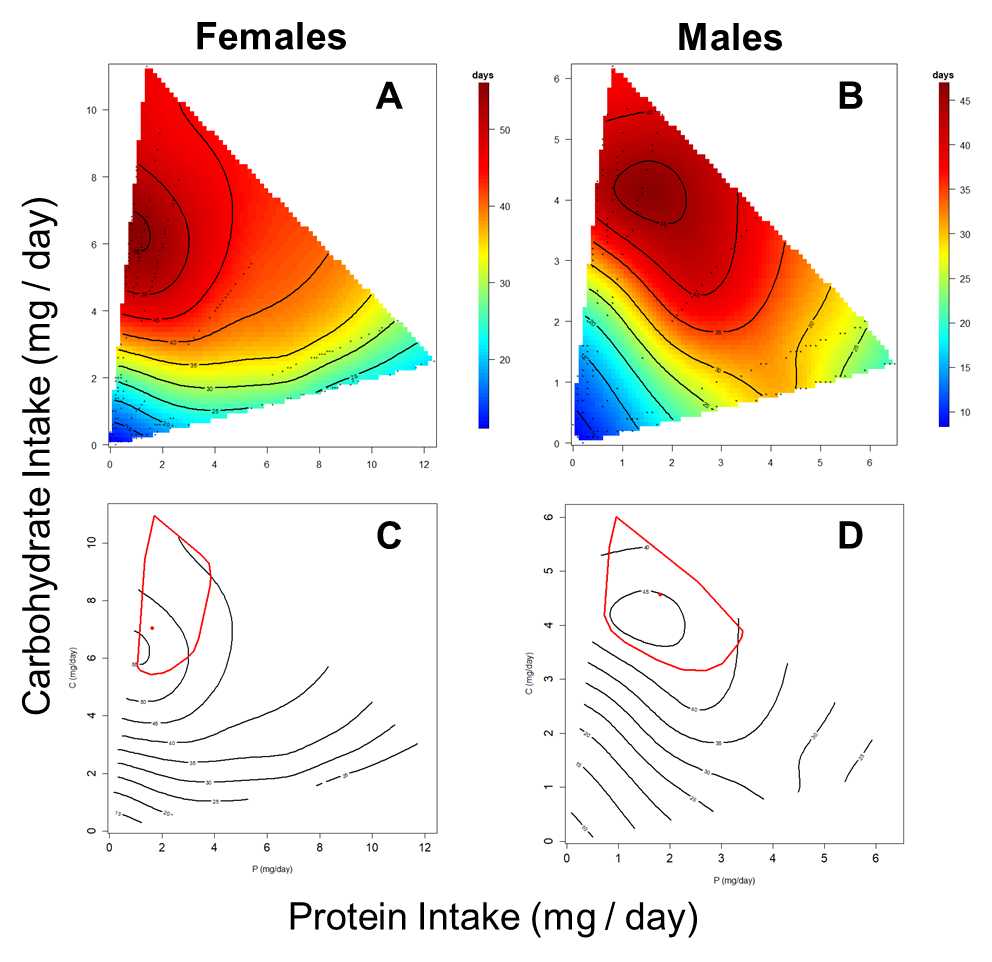

**Figure S2.** Nutritional landscapes examining how protein and carbohydrate intake affect (A) female and (B) male decorated crickets’ (*G. sigillatus*) lifespan. Data are taken from [1]. In (A) and (B), red regions in the TPS contours represent longer lifespans, whereas blue regions represent shorter lifespans. A bootstrapped point estimate of the location of the maximum lifespan for (C) female and (D) male lifespan is provided by the solid red circle, and the solid red line represents the 95% confidence region for this estimate. The dashed black line in (C) and (D) represents the margin of the experimental data. While the contour plots convey the idea of a precisely located landscape peak, the CRs (obtained also via fitting TPS models) show there is considerable uncertainty about their location (CRs were obtained using the program *plot2DConfReg*, see R Functions below and main text for information on how this differs from prior code used for this purpose).

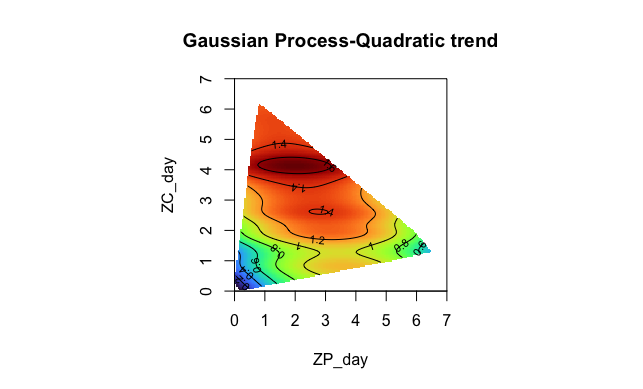

**Figure S3.** A contour plot of male predicted lifetime response in *G. sigillatus* when fitting a Gaussian Process model with a quadratic mean. The quadratic behavior is strongest around the region near the predicted peak, approx. $\left( ZP,ZC \right)=\left( 2.0,4.0 \right)$, and loses strength farther away from the region of stronger curvature, behaving closer to a spline approximation. The quadratic mean permits analysis such as the Lande & Arnold [3] approach. Data come from [1].

### **Text S2: Canonical Analysis**

Canonical Analysis is a common practice when fitting a quadratic polynomial regression in engineering statistics [4,5] and quantitative genetics [6], but seldom applied in GFN studies [7]. Canonical Analysis of *k* nutrients produces eigenvalues $\lambda_{i},i=1,2,...k$ and the corresponding eigenvectors of matrix $\hat{\boldsymbol{\gamma}}$. These indicate properties of the curvature of the response function around the location of the stationary point. If *all* $\lambda_{i}<0,i=1,...,k$, then the response has a peak around the stationary point $\mathbf{z}^{*}=-\frac{1}{2}{\hat{\boldsymbol{\gamma}}}^{-1}\hat{\boldsymbol{\beta}}$. However, the sampling variability of the fitted response needs to be considered, since it affects the variability of the eigenvalues. Any quantity computed as a function of data that may vary if observed again (sampling variability) will exhibit variability itself over repeated sampling. In this case, a way to determine if we have observed a statistically significant peak is to consider the eigenvalues estimated as random variables with sampling variability, and to test $H_{0}:\lambda_{i}=0,i=1,...,k$ formally. If all eigenvalues are significantly less than zero, then this indicates a statistically significant peak has been found.

Mitchell et al. [8] modified the R code of Reynolds et al. [9] to compute distribution-free (permutation-based) *p*-values on all coefficients, including the eigenvalues, of the response model after canonical analysis. This model takes the quadratic polynomial in equation (1) and rotates the axes according to the principal axes of the quadratic form generated by matrix $\hat{\boldsymbol{\gamma}}$. The idea is that it is easier to interpret the fitted surface in the rotated components, $\mathbf{u}$, because contrary to equation (1), it does not contain interaction terms in the rotated components ($u_{i}u_{j},i\neq j)$:

$$\hat{Y}=\hat{\beta}_{0}+{\hat{\mathbf{a}}}^{T}\mathbf{u}+\sum_{i=1}^{k} \hat{\lambda_{i}}u_{i}^{2} (9)$$

where $\mathbf{u}=\mathbf{M}^{T}\mathbf{z}$ are the rotated components, $\mathbf{M}^{T}$ is the $k\times k$ matrix of orthonormal eigenvectors of $\hat{\boldsymbol{\gamma}}$ and the $\hat{\lambda_{i}}$ are the corresponding eigenvalues.

To illustrate, consider again the example of male lifespan in decorated crickets (*G. sigillatus*). Running the code from Mitchell et al. [8] results in the following fitted rotated model:

$$\hat{Y}=\hat{\beta}_{0}-0.16u_{1}-0.31u_{2}-0.11u_{1}^{2}-0.52u_{2}^{2} \left( 10 \right)$$

where the *p*-values are 0.02, 0.0001, 0.46 and 0.001 for $u_{1}$, $u_{2}$, $u_{1}^{2}$ and $u_{2}^{2}$, respectively. $u_{1}^{2}$ and $u_{2}^{2}$ are the eigenvalues of $\hat{\boldsymbol{\gamma}}$ and suggest a function with a maximum (both eigenvalues are negative). The resulting eigenvectors are given by the rows of $\mathbf{M}$ matrix:

$$\mathbf{M}=\left( \begin{matrix} 0.49 & -0.87 \\ -0.87 & -0.49 \end{matrix} \right) (11)$$

From the *p*-values, however, we cannot reject the null hypothesis of $H_{0}:\lambda_{1}=0$. A zero eigenvalue is an indication that along the corresponding eigenvector (or “canonical axis”) we have a “ridge”, rather than a single “peak”. Thus, there is a strong elongation of the fitted surface along the $\mathbf{u}_{1}$ canonical axis. This axis has a direction (equal to the direction of a unit vector along $\mathbf{u}_{1}$) of $\mathbf{M}\left( 1,0 \right)^{T}$, or 0.49P - 0.87C (where P and C are protein and carbohydrate intake, respectively), which is a direction of an axis rotated by about $-{30}^{^{\circ}}$ with respect to the vertical (C) axis. This elongation can be seen (to a certain degree, since it is a TPS smoothing contour) in Figure S2 B & D.

### **Text S3. Analysis of RIPs – the improved power of the Camus and colleagues’ trigonometry approach.**

In the main article we suggest that the vector-based analyses used by Camus and colleagues had strengths over alternative, traditional methodologies. Here, we present a simple example of why that is. In decorated crickets (*Gryllodes sigillatus*) [using data from 10], the RIP is typically more carbohydrate biased in males (1_P_:2.05_C_) than females (1_P_: 1.90_C_). MANOVA shows a significant multivariate effect of sex on $\left\| \boldsymbol{v} \right\|$ and $\alpha$ (Pillai’s Trace = 0.54, *F* _2,237_ = 140.21, *P* = 0.0001), with a follow up ANOVA showing that $\left\| \boldsymbol{v} \right\|$ was significantly higher in females than males (*F*_1,238_ = 273.98, *P* = 0.0001), whereas the opposite pattern occurred for $\alpha$ (*F*_1,238_ = 5.32, *P* = 0.02). However, when analysing this same data using the traditional ANCOVA approach, the interaction between sex and the covariate (protein intake) was not significant (*F*_1,236_ = 0.69, *P* = 0.40), indicating no sex-difference in the RIP. This pattern has been documented in other studies on this species using the traditional ANCOVA approach [1,11].

### **Text S4: Ridge Analysis**

Suppose a response in $k$ traits (nutrients) has been approximated from experimental data with a quadratic regression function. Assuming we wish to find the peak of a fitness response (maximization), the Ridge Analysis consists of solving:

$$\max\hat{Y}\left( \mathbf{z} \right)=\hat{\beta}_{0}+{\hat{\boldsymbol{\beta}}}^{T}\mathbf{z}+\mathbf{z}^{T}\hat{\boldsymbol{\gamma}}\mathbf{z}(12)$$

subject to the constraint:

$$\mathbf{z}^{T}\mathbf{z}=\rho^{2} (13)$$

for increasing values of the radius, $\rho.$ The constraint limits the search for the peak on the surface of a k-dimensional sphere of radius $\rho$ centered at the origin of coordinates. To solve, first form the Lagrangian

$$L\left( \mathbf{z},\mu\right)=\hat{Y}\left( \mathbf{z} \right)-\mu\left( \mathbf{z}^{T}\mathbf{z}-\rho^{2} \right) (14)$$

where $\mu$ is the Lagrange multiplier associated with the spherical constraint. The Hessian of the Lagrangian is:

$$\mathbf{H}\left( \mathbf{z} \right)=\frac{\partial^{2}L}{\partial\mathbf{z}^{2}}=2\left( \hat{\boldsymbol{\gamma}}-\mu\mathbf{I} \right) (15)$$

where $\mathbf{I}$ is a $k\times k$ matrix. Similarly to Canonical Analysis, the eigenvalues of $\mathbf{H}$ determine, depending on their signs, whether the function is convex (valley shaped) or concave (peak shaped), but contrary to Canonical Analysis, the eigenvalues depend on $\mu$, which is chosen by the user when selecting the radius $\rho$. If $\lambda_{1},...,\lambda_{k}$ are the eigenvalues of matrix $\hat{\boldsymbol{\gamma}}$, then $\lambda_{1}-\mu,...,\lambda_{k}-\mu$ are the eigenvalues of $\mathbf{H}\left( \mathbf{z} \right)$. Therefore,

if $\mu>max\{\lambda_{i}\}$ we have found a maximum (peak) on the sphere of radius $\rho=\sqrt{\mathbf{z}^{T}\mathbf{z}}$. Alternatively, if $\mu<min\{\lambda_{i}\}$ we have found a minimum (valley) on the sphere of radius $\rho=\sqrt{\mathbf{z}^{T}\mathbf{z}}$. In either case, the value of $\mu$ selected implies a solution ($\mathbf{z}$) to the constraint optimization problem, obtained from solving:

$$\left( \hat{\boldsymbol{\gamma}}-\mu\mathbf{I} \right)\mathbf{z}=-\frac{1}{2}\hat{\boldsymbol{\beta}} (16)$$

If we want to find the direction from the origin towards the response peak, referred to as the “ridge path”, Hoerl [12] suggested to vary $\mu$ for values larger than $max\{\lambda_{i}\}$. We illustrate this technique with the 2-dimensional example from Hoerl [12], which given its low dimensionality is easiest to understand. We follow this with the ridge analysis of a three-nutrient experiment.

Suppose we have fit the function:

$$\hat{y}=80+0.10z_{1}+0.20z_{2}+0.20z_{1}^{2}+0.10z_{2}^{2}+z_{1}z_{2} (17)$$

where the two traits are standardized, so that we have ${\hat{\boldsymbol{\beta}}}^{T}=\left( 0.10,0.20 \right)$ and:

$$\hat{\boldsymbol{\gamma}}=\left( \begin{matrix} 0.20 & 0.50 \\ 0.50 & 0.10 \end{matrix} \right) (18)$$

which has eigenvalues $\lambda_{1}=-0.35$ and $\lambda_{2}=0.65$. Hence, the response function we fit is a saddle, and its stationary point is of no interest as it is neither a peak nor a valley. The Ridge Analysis of this example is shown in Figure S4.

To reiterate, canonical analyses of a quadratic polynomial model can suggest different shaped surfaces. A saddle shaped surface curves downwards in some directions and upwards in others. In this case, the stationary point is not informative because they reflect neither peaks nor valleys – as discussed above. Ridge analysis will find and report the highest peak or valley –as desired—within the experimental region. Alternatively, canonical analyses can suggest a concave or convex surface, but with an estimated optimum location lying outside the experimental region, e.g. a rising ridge, which can be also identified with a ridge analysis. It is important to note that regardless of the number of nutrients in a GFN experiment, the ridge analysis technique provides only two simple plots to help visualize either saddle, convex or concave response surfaces, including rising ridges. A limitation of these techniques is inherited from quadratic polynomial regression models: the basic underlying model may not be flexible enough to model complex, rugged surfaces. Both canonical analysis and ridge analysis techniques work well when a quadratic polynomial model fits well.

The locus of peak locations obtained via ridge analysis will be subject to uncertainty, as anything computed based on models fitted to noisy data. Below, we provide an R function (*RidgeAnalysis.R*) which performs ridge analysis of a quadratic polynomial model for $3\leq k\leq6$ nutrients, providing confidence bands around all the ridge analysis results displayed in Figure 5A & B.

**Interpretation of the plots generated by the *RidgeAnalysis* R function**

The y-values corresponding with the colored dots in Figure 5A give the coordinate locations (protein, carbohydrate and fat) of the stationary point of the fitted quadratic regression. Since these are located off the darker colored lines (Figure 5A), which provide the location of the global optimal solutions for each $\rho$, this means that the stationary point is not a peak but rather a saddle point. The predicted log median lifespan at the stationary point is displayed as an open circle in Figure 5B, showing it corresponds to a low value of log median lifespan. Confidence bands in Figure 5B indicate uncertainty in the predictions of the response from the fitted model at the locus of optima $\mathbf{z}\left( \rho\right)=(P\left( \rho\right),C\left( \rho,F\left( \rho\right) \right)^{T}$ described by the darker colored lines in Figure 5A (i.e., the log median lifespan is expected to increase on average as C increases and F and P decrease). The wide confidence bands in Figure 5A and B are due to the noise in the data, the number of experimental diets and any lack of fit of the quadratic model.

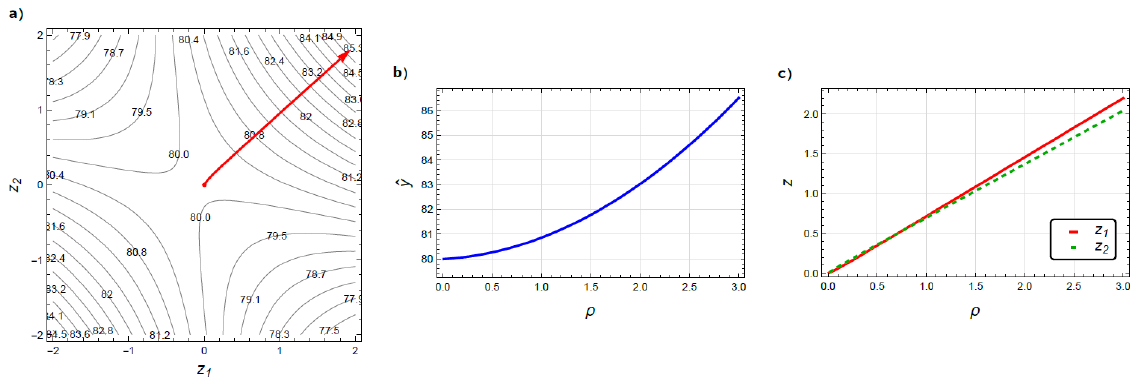

**Figure S4.** An example ridge analysis for two hypothetical traits. (A) The contour plot of a fitted function of $k=2$ traits with the “ridge path” or locus of optimal points (red arrow) that indicates the direction over which the response trait is maximized over increasing spheres. (B) The predicted value of the maximum of the response as the radius $\rho$ of the sphere over which the maximization of $\hat{Y}$ takes place. (C) The coordinates of the peak location for each sphere radius (the ridge path), where the solid red line represents the path for trait 1 (*z*_1_) and the green dashed line represents the path for trait 2 (*z*_2_). Figures (B) and (C) can be drawn for any number of traits, aiding visualization.

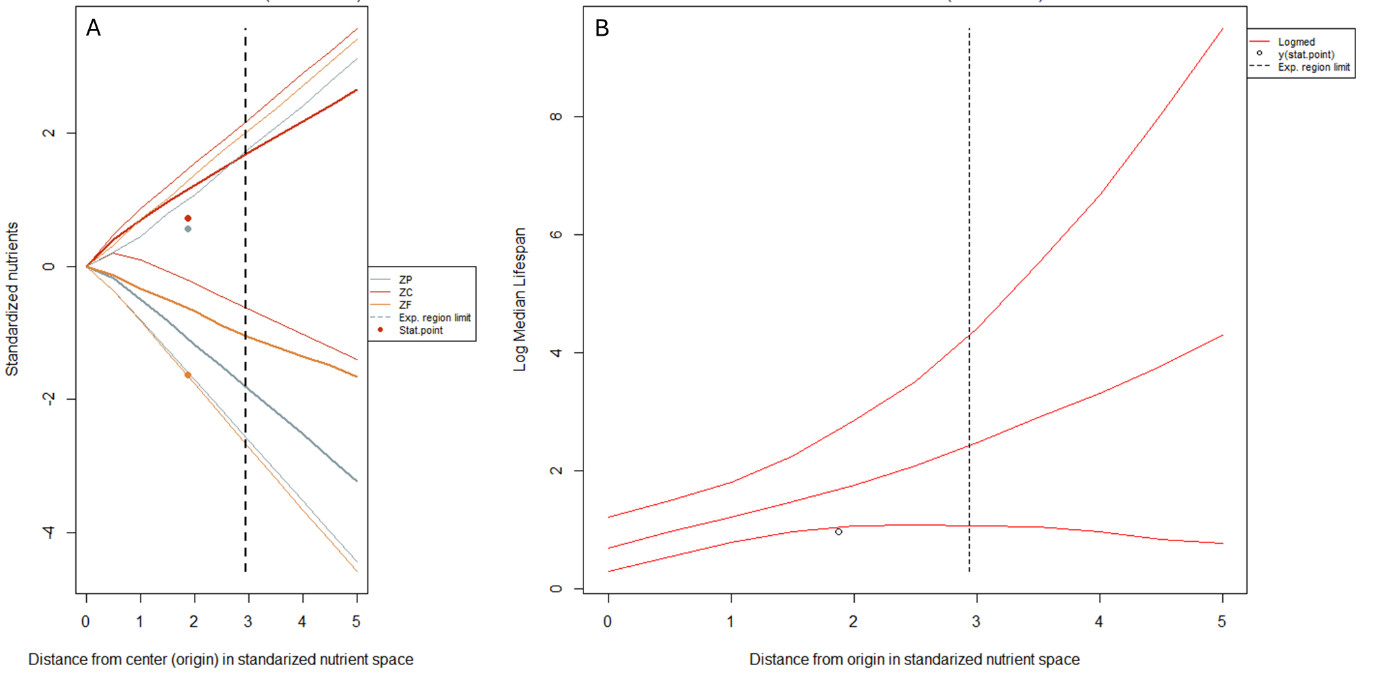

**Figure S5. Ridge analysis for the effects of protein (P), carbohydrate (C) and fat (F) intake on the log median lifespan of mice (data from** [13]**).** (A) The ridge paths (thick lines) for Z-transformed intake of P (grey), C (red) and F (orange). Thin lines of the same colors represent the confidence bands for these ridge paths, and solid circles represent the stationary points for each macronutrient. (B) The predicted response of log median lifespan (thick red line) and the 95 confidence bands (thin red lines) as the radius $\rho$ of the sphere increases. In (A) and (B), the black, dashed vertical line represents the limit of the experimental region.

### **R Functions**

Below we provide code for achieving the analyses featured in the main manuscript. These are:

- **plot2DconfReg** - runs OptimaRegion's desired 2-nutrient confidence region function and draws smoother confidence regions using distfree.cr package. Also returns the CR area.
- **CRAngle** - computes a confidence interval on the angle (theta) between the vectors connecting the origin of coordinates in 2-dimensional nutrient space with location of the peaks (or valleys) of two fitness responses.
- **RidgeAnalysis -** Program to perform a ridge analysis on a quadratic response surface model and to display bootstrapped confidence bands on the ridge paths in k nutrients (k<=10).
- **BootRidge2 -** Computes the half_alpha and 1-half_alpha quantiles of the bootstrapped ridge path for a quadratic polynomial model
- **fitGP** - fits a quadratic mean "universal kriging model" to experiments in 2 nutrients.
- **plotBWContour** – plots a 2D B&W or color contour plot of DaceKrig object km. Masks the plotted surface outside the convex hull of the km@X points.
- **Canonical Analyses tool –** updated version of code from Mitchell et al. [8] with code originally adapted from Reynolds et al. [9].

```
################################################################################
################################################################################
################################################################################
plot2DConfReg<-function (X,Y,CRType=1,nboot=1000,alpha=0.05,lambda=0.04,
                         LB,UB,triangularRegion=FALSE,vertex1,
                         vertex2,xlab="Protein (mg/day)",
                         ylab="C (mg/day)",plotTitle)
  ##############################################################################
{ # Runs OptimaRegion's desired 2-nutrient confidence region function
  # and draws smoother confidence regions using distfree.cr package
  # Also requires MASS and SIBER
  ##############################################################################
  # Arguments
  ##############################################################################
  # CRType: 1 (default) use OptRegionQuad (quadratic regression model)
  #         2 use OptRegionTps (Thin plate spline model)
  # X =n*2 matrix with the values of the 2 regressors (experimental factors) in
  #  the n observations. Note: this can have replicates. They will be eliminated
  #  by the program and the corresponding y-values averaged
  # Y =n*1 vector of response value observations, in the same order correspond-
  #  ing to the rows of X
  # nboot = number of bootstrap simulations (default = 1000)
  # alpha = confidence level (0 < alpha < 1; default = 0.05)
  # lambda = (default =0.04) smoothing constant if CRType = 2 (Tps model)
  # LB = vector of lower bounds (2*1 vector) above which the peak is sought
  # UB   vector of upper bounds (2*1 vector) below which the peak is sought
  # triangularRegion =logical: if TRUE, constrains the maximum points to lie
  #  inside a triangle defined by the coordinates (0,0), and those in
  #  ’vertex1' and 'vertex2', see below (in addition to being constrained to
  #  lie inside the region defined by LB and UB). NOTE: use TRUE when diets
  #  form a triangular experimental region in shape (usually true in GFN
  #  experiments). If FALSE, peaks are only constrained to lie inside the
  #  rectangular region defined by LB and UB. Default is FALSE. This assumes
  #  P and C traits are NOT standardized.
  # vertex1 = times 1 vector with coordinates defining one of the 3 vertices
  #  of a triangular region. Must be provided if triangularRegion is TRUE
  #  (NOTE: vertices numbered clockwise)
  # vertex2 = 2 times 1 vector with coordinates defining a second vertex of a
  #  triangular region (third vertex is (0,0) by default). Must be provided if
  #  triangularRegion is TRUE (NOTE: vertices numbered clockwise)
  # maximization =logical: if TRUE (default) it maximizes (find a CR on global
  #  peak); if FALSE it minimizes (finds CR on global minimum or valley)
  # xlab = text label for x axis in confidence region plot (default: "P
  #  (mg/day)")
  # ylab = text label for y axis in confidence region plot (default: "C
  # (mg/day)")
  # plotTitle = text to display as title of the plot
  ##############################################################################
  # Value
  ##############################################################################
  # Area = area of the 100(1-alpha)% confidence region on the location of the
  # global optimal point
  # meanPoint = a 2x1 vector with the coordinates of the mean optimum point
  # (displayed as a red dot in the CR plot)
  # A plot of the region on the P,C nutrition space is returned as well.
  ##############################################################################
  library(OptimaRegion)
  library(distfree.cr)
  library(MASS)
  library(fields)
  library(SIBER)
  if(CRType==1){
    # Call OptRegionQuad with alpha=0 to generate many bootstrapped optima
    out <- OptRegionQuad(
      X = X, y = Y, LB =LB, UB =UB , alpha=0,nosim=nboot,
      triangularRegion = triangularRegion,vertex1 = vertex1,vertex2 = vertex2)
  }else{
    out <- OptRegionTps(
      X = X, y = Y, LB =LB, UB =UB , alpha=0,nosim=nboot,lambda=lambda,
      triangularRegion = triangularRegion,vertex1 = vertex1,vertex2 = vertex2)
  }
  dataF <- out$xin
  center <- colMeans(dataF)
  cov_matrix <- cov(dataF)
  #Eliminate outliers from the OptimaRegion package
  mahalanobis_dist <- mahalanobis(dataF, center, cov_matrix)
  threshold <- qchisq(0.99, df = ncol(dataF))
  outliers <- round(mahalanobis_dist > threshold)
  out$xin<-out$xin[outliers!=1,]
  out2<-unique(cbind(out$xin[,1],out$xin[,2])) # a 2 col array
  meanPoint<-apply(out2,2,mean)
  #draw contours using Tps function
  tpsfit <- Tps(x=X, Y=Y, lambda = lambda)
  par(pty = "s")
  surface <- predictSurface(tpsfit)
  image(surface, lwd = 2, col = heat.colors(0), cex.axis = 1.35, cex.lab = 1.5)
  # image(surface$x, surface$y, surface$z,
  #     xlim = xlim, ylim = ylim, lwd = 2, col = heat.colors(0),
  #     cex.axis = 1.35, cex.lab = 1.51,xlab="",ylab="")
  contour(surface, add = T, drawlabels = T, lwd = 2, cex.axis = 1.35, cex.lab =
  1.5)
  par(new=TRUE)
  # Add Confidence region contour
  CR<-distfree.cr(cbind(out2[,1],out2[,2]),alpha=alpha,draw=FALSE)
  plot(CR$polygon,xlim=c(min(X[,1]),max(X[,1])),
       ylim=c(min(X[,2]),max(X[,2])),col="red",type="l",lwd=3,axes=FALSE,bty="n"
       ,xlab="P (mg/day)",ylab="C (mg/day)")
  # Close CR region (polygon returned does not close it)
  n_vertices_CR <-dim(CR$polygon)[1]
  lines(x=c(CR$polygon[n_vertices_CR,1],CR$polygon[1,1]),y=
          c(CR$polygon[n_vertices_CR,2],CR$polygon[1,2]),col="red",lwd=3)
  # Plot a dot at the bagged location of peak
  points(meanPoint[1], meanPoint[2],col="red",pch = 19)
  title(main=plotTitle)
  #Compute area of confidence region
  Area<-siberConvexhull(CR$polygon$x,CR$polygon$y)
  return(list(Area=Area$TA,meanPoint=meanPoint))
}
################################################################################
################################################################################
################################################################################

CRAngle <-function(X1,y1,X2,y2,responseType="TPS",alpha=0.05,nboot=200,lambda=
                     0.04,maximization1=TRUE,maximization2=TRUE,LB1,UB1,LB2,UB2,
                   triangularRegion1=FALSE,vertex11,vertex21,triangularRegion2=
                     FALSE,vertex12,vertex22)
{ ## Computes a confidence interval on the angle (theta) between the
  ## vectors connecting the origin of coordinates in 2-dimensional nutrient
  ## space with location of the peaks (or valleys) of two fitness
  ## responses. Note that the distribution of the angle theta is skewed
  ## and therefore the confidence interval is not symmetric around the mean
  ## angle
  ##############################################################################
  # Arguments
  ##############################################################################
  # X1 : nx2 vector of traits for response 1
  # y1 : nx1 vector of fitness values, response 1
  # X2 : nx2 vector of traits for response 2
  # y2 : nx1 vector of fitness values, response 1
  # responseType: use 'TPS' if fitting thin plate spline responses,
  #   'Quad' if fitting quadratic polynomials
  # alpha: 1-confidence level (default: 0.05)
  # nboot : no. of bootstrap simulations (default: 200)
  # maximization1, maximization2: logical. If TRUE, response 1 (or 2) is to be
  # maximized (i.e. a peak is sought), otherwise it is to be minimized
  #  (a valley is sought). Default is to find peaks.
  # lambda : smoothing penalty if a TPS model is selected (default=0.04)
  # LB1	: vector of lower bounds for x (2x1 vector) above which the optimum is
  #   sought for the first response
  # LB2: vector of lower bounds (2x1 vector) above which the optimum is sought
  #   for the second response
  # UB1: vector of upper bounds (2x1 vector) below which the optimum is sought
  #   for the first response
  # UB2: vector of upper bounds  (2x1 vector) below which the optimum is
  #   sought for the second response
  # triangularRegion1:logical If TRUE it will constrain the maximum points of
  #   response 1 to lie inside a triangle defined by the coordinates (0,0),
  #   and those in "vertex11", and "vertex21", see below (in addition to being
  #   constrained to lie inside the region defined by LB1 and UB1). NOTE: use
  #   TRUE when the treatments form a triangular experimental region in shape.
  #   If FALSE, optima will only be constrained to lie inside the rectangular
  #   region defined by LB1 and UB1. Default is FALSE.
  # vertex11: 2 times 1 vector with coordinates defining one of the 3 vertices
  #   of the triangular region where the first response is being optimized. Must
  #   be provided if triangularRegion1 is TRUE (NOTE: vertices numbered
  #   clockwise, with vertex0 fixed to (0,0))
  # vertex21: 2 times 1 vector with coordinates defining a second vertex of a
  #   triangular region where the first response is being optimized. Must be
  #   provided if triangularRegion1 is TRUE
  # triangularRegion2: logical. If TRUE it will constrain the maximum points of
  #   response 2 to lie inside a triangle defined by the coordinates (0,0), and
  #   those in "vertex12", and "vertex22", see below (in addition to being
  #   constrained to lie inside the region defined by LB2 and UB2).NOTE: use
  #   TRUE when the treatments form a triangular experimental region in shape.
  #   If FALSE, optima will only be constrained to lie inside the rectangular
  #   region defined by LB2 and UB2. Default is FALSE.
  # vertex12: 2 times 1 vector with coordinates defining one of the 3 vertices
  #   of the triangular region where the second response is being optimized.
  #   Must be provided if triangularRegion2 is TRUE (NOTE: vertices numbered
  #   clockwise, with vertex0 fixed to (0,0))
  # vertex22 : 2 times 1 vector with coordinates defining a second vertex of a
  #   triangular region where the second response is being optimized. Must be
  #   provided if triangularRegion2 is TRUE
  ##############################################################################
  # Requires package OptimaRegion
  ##############################################################################
  # Value
  ##############################################################################
  # CIRad, CIDeg : 2x1 vectors with the confidence intervals of theta in radians
  #   and degrees
  # meanRad,medianRad: mean and median of theta in radians
  # meanDeg,medianDeg: mean and median of theta in degrees
  ##############################################################################
  library(OptimaRegion)

  #Bootstrap the maxima, but do not trim them (so we set alpha=0)
  if(responseType=="Quad"){
    outA <- OptRegionQuad(X = X1, y = y1, LB =LB1, UB = UB1 , alpha=0,nosim=
                       nboot,maximization = maximization1,triangularRegion=
                       triangularRegion1,vertex1 = vertex11,vertex2 = vertex21)
    outO <- OptRegionQuad(X = X2, y = y2, LB =LB2, UB = UB2 , alpha=0,nosim=
                            nboot,maximization = maximization2,triangularRegion=
                            triangularRegion2,vertex1 = vertex12,vertex2 =
                            vertex22)
  }else{#Fit TPS models instead
    outA <- OptRegionTps(X = X1, y = y1, LB =LB1, UB = UB1 , lambda=lambda,
                         alpha=0,nosim=nboot,maximization = maximization1,
                         triangularRegion=triangularRegion1,vertex1 =
                           vertex11,vertex2 = vertex21)
    outO <- OptRegionTps(X = X2, y = y2, LB =LB2, UB = UB2 , lambda=lambda,
                         alpha=0,nosim=nboot,maximization = maximization2,
                         triangularRegion=triangularRegion2,vertex1 =
                           vertex12,vertex2 = vertex22)
  }

  # Only match the nBoot bootstrapped optima and compute the angle between;
  # that gives nBoot bootstrapped angles

  theta<-vector(length=nboot)
  xA <-c(0,0)
  xO <-c(0,0)
  for (i in 1:nboot){
    xA <- outA$xin[i,]
    xO <- outO$xin[i,]
    cosine <- xA %*% xO / (sqrt(sum(xA^2)) * sqrt(sum(xO^2)))
    cosine <- max(-1, min(1, cosine))   # clamp to valid acos domain
    theta[i] <- acos(cosine)
  }

  # Trim the lower 2.5% and upper 97.5% to get CI

  CI_Angle_Radians <- c(quantile(theta,0.025),quantile(theta,0.975))
  CI_Angle_Degrees <- CI_Angle_Radians*360/(2*pi)

  # Calculate mean and median

  meanRad=mean(theta)
  medianRad=median(theta)
  meanDeg=meanRad*360/(2*pi)
  medianDeg=medianRad*360/(2*pi)
  return(list(CIRad=CI_Angle_Radians,CIDeg=CI_Angle_Degrees,meanRad=meanRad,
              medianRad=medianRad,meanDeg=meanDeg,medianDeg=medianDeg))
}
################################################################################
################################################################################
################################################################################

RidgeAnalysis<-function(dset_path,pset_path,fit_col=1,std_fitness=2,nosim=1000,
                        descent=FALSE,shade=0)
{
  ## Program to perform a ridge analysis on a quadratic response surface and
  ## to display bootstrapped confidence bands on the ridge paths in k
  ## nutrients (k<=10), Ridge analysis finds the point of maximum response on
  ## the fitted quadratic polynomial constrained to be also on the surface of a
  ## hypersphere in k dimensions (centered at the origin in any units the
  ## nutrients are given). Different maximum points are obtained as one varies
  ## the radius of the sphere. This locus of optimal points as a function of the
  ## radii helps to visualize the response maxima in k-dimensional space,
  ## and is especially useful when k >= 3.
  ##
  ## INPUT PARAMETERS
  ## nosim--number of bootstrap resamples to compute bounds on ridge paths
  ## descent--set to TRUE if you wish to do steepest descent (minimization).
  ##   FALSE (Maximization) is the default.
  ## dset_path: (text). Path and name of the nutrients file; e.g.,
  ##  ”F:/05trts.csv" on MS Windows systems. Nutrients MUST be NON standardized.
  ##  This function will always standardize the nutrients and will return the
  ##   ridge paths of the optimal nutrients in both standardized and non-
  ##   standardized units, as well as as percentage. The file must have headers.
  ## pset_path: (text). Path and name fitness response(s) file. The file must
  ##  have headers.
  ## fit_col: (numeric-integer). Column number in the fitness file containing
  ##  the response to analyze (default=1).
  ## std_fitness: (numeric-integer). How to standardize the fitness response
  ##  data:
  ##    1=use relative fitness, 2, use standardized fitness, 0=no scaling/
  ##    standardization (default=2)
  ## shade--Shade confidence bands. 1=yes, 0=no
  ##############################################################################
  ## OUTPUTS
  ## Upon completion: 1) graphs of the k nutrients of the optimal nutrients
  ## as a function of sphere radii (distance to origin), i.e., the "path of
  ## optima"; 2) a graph of the predicted fitness response values at each of the
  ## optimal points along path. These two graphs show 95% confidence bands
  ## (upper and lower limits) for each variable plotted (can be shaded if
  ## desired); and 3) a graph of the k optimal nutrients of the path of
  ## optima expressed as percentages.
  ##
  ## In addition, the following variables are returned:
  ## OptPath - matrix of the k optimal nutrients in standardized units for
  ## increasing spheres around design center
  ## OptPathUnc - matrix of the k optimal nutrients in original units (uncoded)
  ## for increasing spheres around design center
  ## OptPercentages - matrix of optimal nutrients expressed in percentages
  ## for increasing spheres around design center
  ## [Note: these matrices are returned only for spheres up to the design
  ##  boundary, and correspond to the optimal median values from 1000
  ##   bootstrapped iterations.]
  ## dist - radii of the spheres (up to largest inside experimental region) in
  ## standardized units
  ##
  ## PACKAGES REQUIRED
  ## rsm
  ## READ DATA #################################################################
  dset_input<-read.csv(dset_path, header=TRUE, sep=",")
  pset_input<-read.csv(pset_path, header=TRUE, sep=",")
  ###################################################
  # Standardize fitness and nutrients
  ###################################################
  if(std_fitness==1){
    fitness<-pset_input[,fit_col]/mean(pset_input[,fit_col])
  }else{
    if(std_fitness==0){
      fitness<-pset_input[,fit_col]
    }else{
      fitness<-(pset_input[,fit_col]-mean(pset_input[,fit_col]))/
        sd(pset_input[,fit_col])
    }
  }
  Data<-cbind(dset_input, fitness)
  library(rsm)
  d<-dim(Data)
  npoints<-d[1]
  k<-d[2]-1
  # Standardize the nutrients and keep means and variances for transforming back
  # to non-standardized quantities
  meanX<-apply(Data[,1:k],2,mean)
  sdX<-apply(Data[,1:k],2,sd)
  X<-matrix(nrow=npoints,ncol=k)
  for(i in 1:npoints){
    for(j in 1:k){
      X[i,j]<-(Data[i,j]-meanX[j])/sdX[j]
    }
  }
  #Create column names for standardized (Z) nutrients (used in graphs)
  X<-as.data.frame(X)
  for(i in 1:k){
    colnames(X)[i]<-paste("Z",names(Data)[i],sep="")
  }
  Y<-Data[,k+1]
  # Save the labels for graphs. First for standardized nutrients
  # (with the "Z"s added)
  labels_for_legend<-colnames(X)
  # Next for nutrients as percentages (remove "Z", add "%" and remove "_day")
  labels_for_legend_percentages<-gsub("Z", "%", labels_for_legend)
  labels_for_legend_percentages<-gsub("_day", "", labels_for_legend_percentages)
  response_name<-colnames(pset_input)[fit_col]
  #Change labels for columns to be able to use rsm for any number of nutrients
  colnames(X)<-paste0("X",1:k)
  RespBoot<-BootRidge2(X=X,Y=Y,nosim=nosim)

  ## Create a data frame with the desired response
  Xdata<-as.data.frame(cbind(X,Y))
  ## Fit quadratic polynomial model
  switch(k,
         Zmodel<-rsm(Y~1+FO(X1)+PQ(X1),data=Xdata),
         Zmodel<-rsm(Y~1+FO(X1,X2)+PQ(X1,X2)+TWI(X1,X2),data=Xdata),
         Zmodel<-rsm(Y~1+FO(X1,X2,X3)+PQ(X1,X2,X3)+TWI(X1,X2,X3),data=Xdata),
         Zmodel<-rsm(Y~1+FO(X1,X2,X3,X4)+PQ(X1,X2,X3,X4)+TWI(X1,X2,X3,X4),data=
                       Xdata),
         Zmodel<-rsm(Y~1+FO(X1,X2,X3,X4,X5)+PQ(X1,X2,X3,X4,X5)+TWI(X1,X2,X3,X4,
                       X5),data=Xdata),
         Zmodel<-rsm(Y~1+FO(X1,X2,X3,X4,X5,X6)+PQ(X1,X2,X3,X4,X5,X6)+TWI(X1,X2,
                       X3,X4,X5,X6),data=Xdata),
         Zmodel<-rsm(Y~1+FO(X1,X2,X3,X4,X5,X6,X7)+PQ(X1,X2,X3,X4,X5,X6,X7)+TWI(
                       X1,X2,X3,X4,X5,X6,X7),data=Xdata),
         Zmodel<-rsm(Y~1+FO(X1,X2,X3,X4,X5,X6,X7,X8)+PQ(X1,X2,X3,X4,X5,X6,X7,X8)
                       +TWI(X1,X2,X3,X4,X5,X6,X7,X8),data=Xdata),
         Zmodel<-rsm(Y~1+FO(X1,X2,X3,X4,X5,X6,X7,X8,X9)+PQ(X1,X2,X3,X4,X5,X6,X7,
                       X8,X9)+TWI(X1,X2,X3,X4,X5,X6,X7,X8,X9),data=Xdata),
         Zmodel<-rsm(Y~1+FO(X1,X2,X3,X4,X5,X6,X7,X8,X9,X10)+PQ(X1,X2,X3,X4,X5,X6
                       ,X7,X8,X9,X10)+TWI(X1,X2,X3,X4,X5,X6,X7,X8,X9,X10),data=
                       Xdata)
  )
  # Find limit of experimental region, defined as maximum among the max values of
  # all nutrients
  maxDist<--1e40
  for(i in 1:k){
    maxDist<-max(maxDist,max(X[,i]))
  }
  # Run ridge analysis on the mean response fitted
  meanRidge<-steepest(Zmodel)
  # Change margins for adding legends outside graph
  originalMar<-par("mar")
  par(xpd = T, mar = par()$mar + c(0,0,0,5))

  # Plot path of optimal (maximal, by default) response at each radius (each
  # "distance", as called by rsm package)
  plot(meanRidge$dist,RespBoot[,k+1],type = "l",ylim=c(min(RespBoot[,1:(3*k)]),
                       max(RespBoot[,1:(3*k)])),col="black",ylab="Standardized
                       nutrients",xlab="Distance from center (origin) in
                       standarized nutrient space",lwd=2)
  title(main="Locus of optimal nutrients")
  mysubtitle<-"95% confidence bands for each (standardized) nutrient"
  mtext(side = 3, line = 0.25, at = 1, adj = 0.25, mysubtitle)
  color<-c("black","red","limegreen","mediumblue","orange","darkviolet",
           "lightslategrey","cornflowerblue","darksalmon","mediumvioletred")
  for(i in 1:k){
    lines(meanRidge$dist,RespBoot[,i],type="l",lwd=0.5,col=color[i])
  }
  colorindex<-1
  for(i in (k+1):(2*k)){
    lines(meanRidge$dist,RespBoot[,i],type="l",lwd=2,col=color[colorindex])
    colorindex<-colorindex+1
  }
  colorindex<-1
  for(i in (2*k+1):(3*k)){
    lines(meanRidge$dist,RespBoot[,i],type="l",lwd=0.5,col=color[colorindex])
    colorindex<-colorindex+1
  }

  # Shade confidence regions
  if(shade==1){
    x<-seq(0,5,by=0.5)
    for(i in 1:k){
      polygon(c(x,rev(x)),c(RespBoot[,i+2*k], rev(RespBoot[,i])),col=color[i],
              density = 30, angle = 45*i)
    }
  }

  # Add a vertical line at limit of experimental region
  segments(maxDist,min(RespBoot[,1:(3*k)]),maxDist,max(RespBoot[,1:(3*k)]),col=
             "brown",lty=2)
  # Add points at which the stationary point occurs within the experimental
  # region (may not be an optimum)
  sumModel<-summary(Zmodel)
  for (i in 1:k) {
    points( norm(as.matrix(sumModel$canonical$xs),type="F"),
            sumModel$canonical$xs[i],col=color[i],pch=19)
  }
  cat()
  leg<-c(labels_for_legend,"Exp. region limit","Stat.point")
  legend(max(meanRidge$dist)+0.2,0,cex=0.7,legend=leg,col=color[1:k],lwd=1,
         lty=c(rep(1,k),2,NA),pch=c(rep(NA,k+1),19))

  # Restore margins
  par(mar=originalMar)

  # Restore margins
  par(mar=c(5, 4, 4, 2) + 0.1)
  ### Now plot the fitted responses along path
  ### # Change margins for labels
  par(xpd = T, mar = par()$mar + c(0,0,0,5))
  plot(meanRidge$dist,RespBoot$medianY,type = "l",ylim=c(min(RespBoot$lowY),
                 max(RespBoot$highY)),col="red",ylab=response_name,xlab="
                 Distance from origin in standarized nutrient space")
  title(main="Fitness response along path",lwd=2)
  mysubtitle<-"95% confidence band"
  mtext(side = 3, line = 0.25, at = 1, adj = 0, mysubtitle)
  lines(meanRidge$dist,RespBoot$lowY,col="red",lwd=0.5)
  lines(meanRidge$dist,RespBoot$highY,col="red",lwd=0.5)

  # Add point of the response function at stationary value

  xopt<-sumModel$canonical$xs
  intModel<-sumModel$coefficients[1]
  bModel<-as.matrix(Zmodel$b)
  BModel<-Zmodel$B
  yopt<-intModel+xopt%*%(bModel)+xopt%*%BModel%*%xopt
  points(norm(as.matrix(xopt),type="F"),yopt,col="black")
  # Add a vertical line at limit of experimental region
  segments(maxDist,min(RespBoot$lowY),maxDist,max(RespBoot$highY),col="purple",
           lty=2)
  legend(5.2, max(RespBoot$highY),cex=0.7,legend=c(response_name,"y(stat.point)
           ","Exp. region limit"),col=c("red","black","purple"),lwd=1, lty=c(1,
           NA,2),pch=c(NA,1,NA))
  # Restore margins
  par(mar=originalMar)

  # Return path of global optima and transform to uncoded nutrients and
  # percentages (use low, medians and high from bootstraps)
  OptimalPath<-RespBoot[,(k+1):(2*k)] #these are the medians of the optima
  names(OptimalPath)<-c("ZP","ZC","ZL")
  OptimalPathUncoded<-matrix(ncol=k,nrow=11)
  OptimalPercentage<-matrix(ncol=k,nrow=11)
  for(i in 1:11){
    for(j in 1:k){
      #note: we make uncoded nutrients (usually, in grams) non-negative
      OptimalPathUncoded[i,j]<-max(0,OptimalPath[i,j]*sdX[j]+meanX[j])
    }
    sumOptPathUnc<-sum(OptimalPathUncoded[i,])
    # sumOptPathUncLow<-sum(OptimalPathUncodedLow[i,])
    #  sumOptPathUncHigh<-sum(OptimalPathUncodedHigh[i,])
    for(j in 1:k){
      OptimalPercentage[i,j]<-OptimalPathUncoded[i,j]/sumOptPathUnc
    }
  }
  OptimalPathUncoded<-as.data.frame(OptimalPathUncoded)
  names(OptimalPathUncoded)<-c("P","C","L")
  OptimalPercentage<-as.data.frame(OptimalPercentage)
  names(OptimalPercentage)<-c("P%","C%","L%")
  # Compute largest index corresponding to sphere limiting the exp. region
  for(i in 1:11){
    if(meanRidge[i,1]>maxDist){
      break #break so that index (i-1) on exit is the last sphere in DOE
    }
  }
  limitIndex<-i-1
  # Plot percentages for the optimal path of nutrients at each radius
  # (each "distance", as called by rsm package)
  par(xpd = T, mar = par()$mar + c(0,0,0,5))

  # Plot path of optimal (maximal, by default) fitness response at each radius
  plot(meanRidge$dist,OptimalPercentage[,1],type = "l",ylim=c(0,1),col="black",
       ylab="Percentages",xlab="Distance from center (origin) in standarized
nutritional space",lwd=2)
  title(main="Locus of optimal nutrients")
  mysubtitle<-"Each nutrient expressed as a percentage"
  mtext(side = 3, line = 0.25, at = 1, adj = 0.25, mysubtitle)
  color<-c("black","red","limegreen","mediumblue","orange","darkviolet",
           "lightslategrey","cornflowerblue","darksalmon","mediumvioletred")
  for(i in 2:k){
    lines(meanRidge$dist,OptimalPercentage[,i],type="l",lwd=2,col=color[i])
  }
  # Add a vertical line at limit of experimental region
  segments(maxDist,0,maxDist,1,col="brown",lty=2)
  # Add legend
  leg<-c(labels_for_legend_percentages,"Exp. region limit")
  legend(max(meanRidge$dist)+0.2,0.7,cex=0.7,legend=leg,col=color[1:k],lwd=1,
         lty=c(rep(1,k),2,NA),pch=c(rep(NA,k+1),19))

  # Return ridge paths of median path only, up to spheres inside the
  # experimental region; return also radius  of largest sphere limiting
  # design
  return(list(OptPath=OptimalPath[1:limitIndex,],OptPathUnc=OptimalPathUncoded[
    1:limitIndex,],OptPercentage=OptimalPercentage[1:limitIndex,],dist=
      meanRidge$dist[1:limitIndex]))
}#end of main function

###############################################################################
###############################################################################
###############################################################################
BootRidge2<-function(X,Y,nosim=500,half_alpha=0.025){
 ##Computes the half_alpha and 1-half_alpha quantiles of the bootstrapped ridge
 ##path for a quadratic polynomial model (default: half_alpha=0.025 means
 ##compute 95% quantiles as confidence limits. NOTE: ridge path is not path of
 ##steepest ascent, it is the locus of optima on spheres of increasing radius,
 ##a locus that may result in a non-monotonically increasing response along
 ##it)

  ## Setup quadratic polynomial model in k factors
  a<-dim(X)
  k<-a[2]
  no_points<-a[1]
  colnames(X)<-paste0("X",1:k)
  Xdata<-as.data.frame(cbind(X,Y))
  ## Fit model to original data and compute the residuals
  switch(k,
         Z<-rsm(Y~1+FO(X1)+PQ(X1),data=Xdata),
         Z<-rsm(Y~1+FO(X1,X2)+PQ(X1,X2)+TWI(X1,X2),data=Xdata),
         Z<-rsm(Y~1+FO(X1,X2,X3)+PQ(X1,X2,X3)+TWI(X1,X2,X3),data=Xdata),
         Z<-rsm(Y~1+FO(X1,X2,X3,X4)+PQ(X1,X2,X3,X4)+TWI(X1,X2,X3,X4),data=
                Xdata),
         Z<-rsm(Y~1+FO(X1,X2,X3,X4,X5)+PQ(X1,X2,X3,X4,X5)+TWI(X1,X2,X3,X4,X5),
                data=Xdata),
         Z<-rsm(Y~1+FO(X1,X2,X3,X4,X5,X6)+PQ(X1,X2,X3,X4,X5,X6)+TWI(X1,X2,X3,X4,
                X5,X6),data=Xdata),
         Z<-rsm(Y~1+FO(X1,X2,X3,X4,X5,X6,X7)+PQ(X1,X2,X3,X4,X5,X6,X7)+TWI(X1,X2,
                X3,X4,X5,X6,X7),data=Xdata),
         Z<-rsm(Y~1+FO(X1,X2,X3,X4,X5,X6,X7,X8)+PQ(X1,X2,X3,X4,X5,X6,X7,X8)+
                TWI(X1,X2,X3,X4,X5,X6,X7,X8),data=Xdata),
         Z<-rsm(Y~1+FO(X1,X2,X3,X4,X5,X6,X7,X8,X9)+PQ(X1,X2,X3,X4,X5,X6,X7,X8,
                X9)+TWI(X1,X2,X3,X4,X5,X6,X7,X8,X9),data=Xdata),
         Z<-rsm(Y~1+FO(X1,X2,X3,X4,X5,X6,X7,X8,X9,X10)+PQ(X1,X2,X3,X4,X5,X6,X7
                ,X8,X9,X10)+TWI(X1,X2,X3,X4,X5,X6,X7,X8,X9,X10),data=Xdata),
  )
  res<-Z$residuals-mean(Z$residuals)
  ## Create matrices to save bootstrapped paths
  pathX<-array(rep(NaN,k*nosim*11),c(k,nosim,11))
  Yh<-matrix(ncol=nosim,nrow=11)
  ## Bootstrap nosim paths
  for(i in 1:nosim){
    indices<-sample(1:no_points,replace = TRUE)
    ystar<-fitted(Z)+res[indices]
    datastar<-data.frame(cbind(X,ystar))
    switch(k,
           Zstar<-rsm(ystar~1+FO(X1)+PQ(X1),data=datastar),
           Zstar<-rsm(ystar~1+FO(X1,X2)+PQ(X1,X2)+TWI(X1,X2),data=datastar),
           Zstar<-rsm(ystar~1+FO(X1,X2,X3)+PQ(X1,X2,X3)+TWI(X1,X2,X3),data=
                    datastar),
           Zstar<-rsm(ystar~1+FO(X1,X2,X3,X4)+PQ(X1,X2,X3,X4)+TWI(X1,X2,X3,X4),
                    data=datastar),
           Zstar<-rsm(ystar~1+FO(X1,X2,X3,X4,X5)+PQ(X1,X2,X3,X4,X5)+TWI(X1,X2,X3
                    ,X4,X5),data=datastar),
           Zstar<-rsm(ystar~1+FO(X1,X2,X3,X4,X5,X6)+PQ(X1,X2,X3,X4,X5,X6)+
                    TWI(X1,X2,X3,X4,X5,X6),data=datastar),
           Zstar<-rsm(ystar~1+FO(X1,X2,X3,X4,X5,X6,X7)+PQ(X1,X2,X3,X4,X5,X6,X7)
                    +TWI(X1,X2,X3,X4,X5,X6,X7),data=datastar),
           Zstar<-rsm(ystar~1+FO(X1,X2,X3,X4,X5,X6,X7,X8)+PQ(X1,X2,X3,X4,X5,X6
                    ,X7,X8)+TWI(X1,X2,X3,X4,X5,X6,X7,X8),data=datastar),
           Zstar<-rsm(ystar~1+FO(X1,X2,X3,X4,X5,X6,X7,X8,X9)+PQ(X1,X2,X3,X4,X5
                    ,X6,X7,X8,X9)+TWI(X1,X2,X3,X4,X5,X6,X7,X8,X9),data=datastar),
           Zstar<-rsm(ystar~1+FO(X1,X2,X3,X4,X5,X6,X7,X8,X9,X10)+PQ(X1,X2,X3,X4
                    ,X5,X6,X7,X8,X9,X10)+TWI(X1,X2,X3,X4,X5,X6,X7,X8,X9,X10),
                      data=datastar),
    )
    if (class(try(path<-steepest(Zstar),silent = TRUE))=="try-error"){
      ## ridge gives an error, skip this iteration
      i<-i-1
    }
    else{
      ## no error, save path
      #dataPath<-data.matrix(path)
      for( j in 1:k){
        pathX[j,i,]<-path[,j+1]
      }
      Yh[,i]<-path[,k+3]
    }
  }
  low<-matrix(0,ncol=k,11)
  lowY<-vector(length=11)
  median<-matrix(0,ncol=k,11)
  medianY<-vector(length=11)
  high<-matrix(0,ncol=k,11)
  highY<-vector(length=11)
  ## Compute quantiles (low, median and high)
  for(i in 1:11){
    for(j in 1:k){
      low[i,j]<-quantile(pathX[j,,i],half_alpha,na.rm = TRUE)
      median[i,j]<-quantile(pathX[j,,i],0.5,na.rm = TRUE)
      high[i,j]<-quantile(pathX[j,,i],1-half_alpha,na.rm = TRUE)
    }
    lowY[i]<-quantile(Yh[i,],half_alpha,na.rm = TRUE)
    medianY[i]<-quantile(Yh[i,],0.5,na.rm = TRUE)
    highY[i]<-quantile(Yh[i,],1-half_alpha,na.rm = TRUE)
  }
  return(data.frame(cbind(low,median,high,lowY,medianY,highY)))
}
################################################################################
################################################################################
################################################################################
fitGP<-function(dset_path,pset_path,fit_col=1,covName="gauss",iter=10,
           std_fitness=1,alsoFitConsMean=FALSE,nuggetIndicator=TRUE,xlim,ylim){
  # Fit a quadratic mean "universal kriging model"
  # to experiments in 2 nutrients. Requires package DiceKriging.
  ##############################################################################
  # Arguments
  # dset_path: (text). Path and name of the nutrients file; e.g.,"F:/05trts.csv"
  # on MS Windows systems. Nutrients MUST be NON standardized. This program will
  # always standardize the nutrients. The file must be .csv, and have headers.
  # pset_path: (text). Path and name for the fitness response(s) file.
  #   The file must be .csv and have headers.
  # fit_col: column # in data file corresponding to the fitness response to
  #   analyze
  # covName: use "gauss" (default-smooth) or "powexp" (more jagged) for
  #   powered exponential. It is suggested to go with gauss.
  # iter: no. of initial points for maximum likelihood
  # std_fitness: How to standardize fitness. 1=use relative fitness (default),
  #   2, use standardized fitness, 0=no scaling/standardization
  # alsFitConsMean: if TRUE, also fit a constant mean GP
  # nuggetIndicator: additional error term (suggested to leave default TRUE for
  #   numerical stability)
  #   xlim and ylim: limits for plot, in z-units. Default is to
  #    let function determine the scale (Warning: may be too big)
  #   Values returned
  #############################################################################
  #   fitted km object from DiceKrig,
  #   yhat=predictions at observed points
  #   resY=residuals of predictions
  #   beta=beta vector (main effects),
  #   Xexpanded=expanded matrix of traits to include interaction and quadratic
  #     columns
  #   y=observed response data (nx1)
  #   SigmaInv = inverse of covariance matrix (nxn)
  #   muX vector of fitted mean response values for all diets/points (nx1)

  covXX<-function(x){
    #Compute covariance vector assuming quadratic mean model
    C<-matrix(ncol=1,nrow=n)
    for(i in 1:n){
      d1<-abs(x[1]-X[i,1])
      d2<-abs(x[2]-X[i,2])
      if(covName=="powexp"){
        ## Assume power exponential covariance
        C[i]<-sigma2*exp(-abs(d1/theta[1])^(p[1])-abs(d2/theta[2])^(p[2]))
      }else{
        ## Assume Gaussian (smoother) covariance
        C[i]<-sigma2*exp(-1/2*(d1/theta[1])^2-1/2*(d2/theta[2])^2)
      }
    }
    return(C)
  }

  covXXConst<-function(x){
    #Assume constant mean
    C<-matrix(ncol=1,nrow=n)
    for(i in 1:n){
      d1<-abs(x[1]-X[i,1])
      d2<-abs(x[2]-X[i,2])
      if(covName=="powexp"){
        ## Assume power exponential covariance
        C[i]<-sigma2Const*exp(-abs(d1/thetaConst[1])^(pConst[1])-abs(d2/
              thetaConst[2])^(pConst[2]))
      }else{
        ## ASSUME GAUSSIAN
        C[i]<-sigma2Const*exp(-1/2*(d1/thetaConst[1])^2-1/2*(d2/
              thetaConst[2])^2)
      }
    }
    return(C)
  }

  yhatfun<-function(x){
    C<-covXX(x)
    xexp<-c(1,x[1],x[2],x[1]^2,x[2]^2,x[1]*x[2])
    y<-t(xexp)%*%beta+t(C)%*%SigmaInvRes
    return(y)
  }

  yhatfunConst<-function(x){
    CConst<-covXXConst(x)
    y<-betaConst+t(CConst)%*%SigmaInvResConst
    return(y)
  }

  library(DiceKriging)

  dset_input<-read.table(dset_path, header=TRUE, sep=",")
  pset_input<-read.table(pset_path, header=TRUE, sep=",")
  if(std_fitness==1){
    y<-pset_input[,fit_col]/mean(pset_input[,fit_col])
  }else{
    if(std_fitness==0){
      y<-pset_input[,fit_col]
    }else{
      y<-(pset_input[,fit_col]-mean(pset_input[,fit_col]))/sd(pset_input[,
           fit_col])
    }
  }
  X<-as.matrix(dset_input[,1:2])
  colnames(X)<-NULL ##NOTE: X MUST HAVE NO COLUMN NAMES
  #########################################
  X1<-X[,1]
  X2<-X[,2]
  ##Quadratic mean model (universal Kriging)
  KmodQ<-km(formula = y ~ 1 + X1 + X2 + X1:X2 + I(X1^2) +I(X2^2) ,design=X,
         response=y,nugget.estim = nuggetIndicator,covtype = covName,multistart
         =iter,control=list(trace=FALSE))
  # Compute predicted surface "manually" to check km computations
  n<-dim(X)[1]
  beta<-KmodQ@trend.coef
  Xexpanded<-as.matrix(cbind(rep(1,n),X[,1],X[,2],X[,1]^2,X[,2]^2,X[,1]*X[,2]))
  muX<-Xexpanded%*%beta
  T<-KmodQ@T
  p<-KmodQ@covariance@shape.val
  theta<-KmodQ@covariance@range.val
  nugget<-KmodQ@covariance@nugget
  sigma2<-KmodQ@covariance@sd2
  SigmaInv<-solve(t(T)%*%T)
  resY=y-muX
  SigmaInvRes<-SigmaInv%*%resY
  yhat<-matrix(nrow=n,ncol=1)
  for (i in 1:n){
    C<-covXX(x=X[i,])
    xexp<-c(1,X[i,1],X[i,2],X[i,1]^2,X[i,2]^2,X[i,1]*X[i,2])
    yhat[i]<-t(beta)%*%xexp + t(C)%*%SigmaInvRes
  }
  if(alsoFitConsMean){
    # Constant mean model
    KmodConst<-km(formula = y ~ 1,design=X,response=y,nugget.estim =
                    nuggetIndicator,covtype = covName,multistart=iter,
                  control=list(trace=FALSE))
    # Compute predicted surface "manually"
    n<-dim(X)[1]
    betaConst<-KmodConst@trend.coef
    XexpandedConst<-as.matrix(rep(1,n))
    muXConst<-XexpandedConst%*%betaConst
    TConst<-KmodConst@T
    pConst<-KmodConst@covariance@shape.val
    thetaConst<-KmodConst@covariance@range.val
    nuggetConst<-KmodConst@covariance@nugget
    sigma2Const<-KmodConst@covariance@sd2
    SigmaInvConst<-solve(t(TConst)%*%TConst)
    resYConst=y-muXConst
    SigmaInvResConst<-SigmaInvConst%*%resYConst
    yhatConst<-matrix(nrow=n,ncol=1)
    for (i in 1:n){
      CConst<-covXX(x=X[i,])
      yhatConst[i]<-betaConst + t(CConst)%*%SigmaInvResConst
    }
  }
  ### Plot contours. Requires function plotBWContour

  plotBWContour(km = KmodQ,title = "Gaussian Process-Quadratic trend",xlim=xlim
      ,ylim=ylim)
  if(alsoFitConsMean){
    plotBWContour(km = KmodConst,title = "Gaussian Process-constant trend",xlim
      =xlim,ylim=ylim)
    return(list(kmObjectQuad=KmodQ,yhat=yhat,resY=resY,beta=beta,Xexpanded=
                  Xexpanded,y=y,SigmaInv=SigmaInv,muX=muX,yhatConst=yhatConst,
                resYConst=resYConst,betaConst=betaConst,XexpandedConst=
                  XexpandedConst,SigmaInvConst=SigmaInvConst,muXConst=muXConst,
                KmodObjectConst=KmodConst))
  }else{
    return(list(kmObjectQuad=KmodQ,yhat=yhat,resY=resY,beta=beta,Xexpanded=
                  Xexpanded,y=y,SigmaInv=SigmaInv,muX=muX))
  }
}

################################################################################
################################################################################
################################################################################
plotBWContour <- function(km = out$kmObject, title = "Gaussian Process fit",
                       xlab = "ZP_day", ylab = "ZC_day", BW = FALSE,
                       nlevels = 10, ncol = 200, colPalette = NULL,xlim,ylim) {
  # 2D B&W or color contour plot of DaceKrig object km. Masks the plotted
  #   surface outside the convex hull of the km@X points. Requires Fields
  #   package
  ################################################################################
  # Arguments
  #
  # km: km object with km@X; predict(km, newdata=...) returns $mean
  # BW: if TRUE do original B/W; if FALSE show colored height map
  # nlevels: number of contour levels (for labeled contours)
  # ncol: number of colors in the continuous palette (higher -> smoother)
  # colPalette: optional function(n) returning n colors. Default is
  #   smooth dark-blue->...->red fromFields package.
  #
  library(fields)
  if (is.null(colPalette)) {
    base.cols <- tim.colors(100)
    colPalette <- function(n) grDevices::colorRampPalette(base.cols, space =
       "Lab")(n)
  }

  # --- grid over data range ---
  x1 <- seq(min(km@X[, "X1"]), max(km@X[, "X1"]), length.out = 151)
  x2 <- seq(min(km@X[, "X2"]), max(km@X[, "X2"]), length.out = 151)
  gr <- expand.grid(X1 = x1, X2 = x2)

  # --- convex hull mask ---
  pts      <- as.matrix(km@X[, c("X1", "X2")])
  ch       <- grDevices::chull(pts)
  hullpoly <- pts[c(ch, ch[1]), , drop = FALSE]
  inside   <- sp::point.in.polygon(gr$X1, gr$X2,
                                   hullpoly[, 1], hullpoly[, 2]) > 0

  # --- predict & mask ---
  pred       <- predict(km, newdata = gr, type = "UK", se.compute = FALSE)
  zvec       <- pred$mean
  zvec[!inside] <- NA
  z      <- matrix(zvec, nrow = length(x1), ncol = length(x2))
  levels <- pretty(range(z, na.rm = TRUE), n = nlevels)

  # --- compute default square limits from data, honour user overrides ---
  xr           <- range(x1)
  yr           <- range(x2)
  center_x     <- mean(xr);  center_y <- mean(yr)
  half_range   <- max(diff(xr), diff(yr)) / 2
  default_xlim <- c(center_x - half_range, center_x + half_range)
  default_ylim <- c(center_y - half_range, center_y + half_range)
  if (missing(xlim)) xlim <- default_xlim
  if (missing(ylim)) ylim <- default_ylim

  # --- force square plot region; restore on exit ---
  old_pty <- par(pty = "s")
  on.exit(par(old_pty), add = TRUE)

  if (BW) {
    contour(x1, x2, z, levels = levels, drawlabels = FALSE,
            xlab = xlab, ylab = ylab, main = title, col = "black",
            xlim = xlim, ylim = ylim)
  } else {
    colors  <- colPalette(ncol)
    zrange  <- range(z, na.rm = TRUE)
    zbreaks <- seq(zrange[1], zrange[2], length.out = ncol + 1)
    image(x1, x2, z, col = colors, breaks = zbreaks,
          xlab = xlab, ylab = ylab, main = title,
          xlim = xlim, ylim = ylim)
    contour(x1, x2, z, levels = levels, drawlabels = FALSE, add = TRUE,
            col = "black", labcex = 0.8)
  }

  # --- inline contour labels, rotated to follow line ---
  cls <- contourLines(x1, x2, z, levels = levels)
  for (cl in cls) {
    i     <- floor(length(cl$x) / 2)
    dx    <- cl$x[min(i + 1, length(cl$x))] - cl$x[max(i - 1, 1)]
    dy    <- cl$y[min(i + 1, length(cl$y))] - cl$y[max(i - 1, 1)]
    angle <- atan2(dy, dx) * 180 / pi
    text(cl$x[i], cl$y[i], labels = format(cl$level, digits = 3),
         srt = angle, cex = 0.7)
  }
}


################################################################################
################################################################################
################################################################################

#To reproduce some of the results in the paper, those with data from the
#Hawkes et al. lifetime response data for males and females, read the data as
#follows assuming csv files:

setwd("~/Documents/R_programs/Hunt_CRs/Deposit of R codes for nutrition/")

Males<-read.csv("HawkesMales.csv")
Females<-read.csv("HawkesFemales.csv")
# setup data
XM<-cbind(Males$P,Males$C)
XF<-cbind(Females$P,Females$C)
yM<-Males$LS
yF<-Females$LS
```

```
################################################################################
# R Script for Permutation Based Hypothesis Tests of the Eigenvalues from a
# Canonical Analysis of the Gamma Matrix of Quadratic and Correlational
# Selection Gradients summary
# Original version by npajewski at ms.soph.uab.edu
# Modified November 2019 by E. del Castillo (Penn State U.) to return the
# permutation p-values of ALL coefficients in the rotated (but not translated)
# canonical model ("A-canonical form" as used by Phillips/Arnold)
################################################################################
#                              PROGRAM NOTES                                   #
################################################################################
# 0. Program runs similarly as original code in Reynolds et al. paper
# 1. R available from http://www.r-project.org/
# 2. This program uses the "car"  and "abind" R packages, these packages need to
# be installed prior to using the script.
# 3. Users simply need edit the file paths and parameter settings within the
# user input section. The entire code can then simply be copied
# (CNTL-A then CTNL-C) and pasted into the R window
################################################################################
#                      DESCRIPTION OF INPUT FILE FORMATS                       #
################################################################################
# The script expects 2 files + an optional covariates file as input. The default
# is to have these files in comma delimited format (.csv), although appropriate
# changes for tab delimited data are documented below.
# 1. Fitness components file. Each fitness component is a column, rows denote
# samples. This file can have multiple components, user specifies which fitness
# component to analyze by setting fit_col to the desired column in this file.
# 2. Traits file. Rows index individuals (samples), columns index traits.
# 3. Covariates file (optional). Same format as traits file, although inclusion
# of covariates is optional
# Note that each file should contain a header row containing names for the
# appropriate fitness component, trait, or covariate.
################################################################################
#                           BEGIN USER INPUT SECTION                           #
#           (Note the direction of slashes in specifying file paths)           #
################################################################################
## Path to traits file; e.g.,"F:/05trts.csv"
dset_path<-"~/Documents/R_programs/Hunt_CRs/Mixture_Amount/MalesTraits.csv"
# Path to fitness components file; e.g.,"F:/05fit.csv"
pset_path<-"~/Documents/R_programs/Hunt_CRs/Mixture_Amount/MalesFitness.csv"
cov_flag<-0 # 0=No covariates, 1=Include covariates
cov_path<-"...." # Path to covariates file; e.g.,"F:/05cov.csv"
fit_col<-2 # column to use in fitness response file
std_traits<-0 # Standardize traits? 1=Yes, 0=No
std_fitness<-2 # How to standardize fitness. 1=use relative fitness, 2, use
#standardized fitness, 0=no scaling/standardization
num_perm<-1000 # Number of permutations
piter<-100 # Print out progress from permutation testing every X permutations
######################## Reading in Datafiles ##################################
# Code is expecting comma delimited data, for tab delimited change to sep=" "
dset_input<-read.table(dset_path, header=TRUE, sep=",")
pset_input<-read.table(pset_path, header=TRUE, sep=",")
if(cov_flag==1){
  cset_input<-read.table(cov_path, header=TRUE, sep=",")
}
################################################################################
#                            END USER INPUT SECTION                            #
################################################################################
library(car)
library(abind)
cat("Cleaning out observations with missing fitness, trait, or covariate
    measurements...\n")
if(cov_flag==0){ # No covariates
tset_input<-cbind(dset_input, pset_input[,fit_col])
tset<-na.omit(tset_input)
num_traits<-ncol(dset_input)
fit<-tset[,num_traits+1]
end_idx<-num_traits+1
traits<-tset[,-end_idx]
num_obs<-nrow(traits)
}else{ # Include covariates
tset_input<-cbind(dset_input, cset_input, pset_input[,fit_col])
tset<-na.omit(tset_input)
srt_idx<-ncol(dset_input)+1
end_idx<-ncol(dset_input)+ncol(cset_input)
traits<-tset[,1:ncol(dset_input)]
cset<-tset[,srt_idx:end_idx]
fit<-tset[,end_idx+1]
num_traits<-ncol(traits)
num_obs<-nrow(traits)
num_cov<-ncol(cset)
}
################################
# Standardize traits and fitness
################################
if(std_fitness==1){
  cat("Converting to relative fitness....\n")
  relfit<-fit/mean(fit)
}else{
  if(std_fitness==0){
    relfit<-fit
  }else{
    relfit<-(fit-mean(fit))/sd(fit)
  }
}
relfit<-as.data.frame(relfit)
names(relfit)<-c("relfit")
if(std_traits==0){
strait<-traits
}else{
cat("Standardizing traits....\n")
strait<-matrix(rep(0.0, num_obs*num_traits), nrow=num_obs)
for(j in 1:num_traits){
for(i in 1:num_obs){
strait[i,j]<-(traits[i,j]-mean(traits[,j]))/sd(traits[,j])
}
}
}
strait<-as.data.frame(strait)
names(strait)<-names(traits)
# Create cross-product and quadratic terms for response surface model
cat("Creating cross-product and quadratic model terms....\n")
for(i in 1:num_traits){
for(j in i:num_traits){
newterm<-strait[,i]*strait[,j]
temp_names<-names(strait)
strait<-cbind(strait,newterm)
names(strait)<-c(temp_names,paste(names(strait)[i],names(strait)[j],sep="_"))
}
}
################################
# Build formula object
################################
cat("Fitting response surface model....\n")
if(cov_flag==1){
cat("Including covariates in model....\n")
jstrait<-strait
strait<-cbind(strait,cset)
}
main_effects = paste(names(strait),collapse="+")
form1<-as.formula(paste(names(relfit),"~",main_effects,sep=""))
dset2<-as.data.frame(cbind(relfit,strait))
rsmod<-lm(form1,dset2)
cat("Constructing gamma matrix and calculating canonical coefficients....\n")
gamma<-matrix(rep(0.0, num_traits*num_traits), nrow=num_traits)
num_terms<-ncol(strait)
index<-num_traits+2
for(i in 1:num_traits){
for(j in i:num_traits){
if(i==j){
gamma[i,j]<-2.0*rsmod$coefficients[index]
gamma[j,i]<-gamma[i,j]
index<-index+1
}else{
gamma[i,j]<-rsmod$coefficients[index]
gamma[j,i]<-gamma[i,j]
index<-index+1
}
}
}
m<-eigen(gamma)$vectors
obs_m<-m
# extract the coefficient of linear terms of rotated canonical model
a<-rsmod$coefficients[2:(num_traits+1)]%*%m
# extract coefficients of quadratic terms, adding zeroes for interactions
coeffsQuad<-matrix(rep(0.0, num_terms-num_traits), ncol=num_terms-num_traits)
idx<-1
eigval<-eigen(gamma)$values
for(i in 1:num_traits){
  for(j in i:num_traits){
    if(i==j){
      coeffsQuad[idx]<-eigval[i]
    }else{
      coeffsQuad[idx]<-0.0
    }
    idx<-idx+1
  }
}
# Put together linear and quadratic coefficients (thetas and lambdas in
# Reynolds and in Hunt)
can_coef<-abind(a,coeffsQuad)
y<-as.matrix(strait[,(1:num_traits)])%*%m
for(i in 1:num_traits){
for(j in i:num_traits){
newterm<-y[,i]*y[,j]
y<-cbind(y,newterm)
}
}
temp_names<-c("Z_1")
numc<-ncol(y)
for(i in 2:numc){
temp_names<-c(temp_names,paste("Z",i,sep="_"))
}
Z<-as.data.frame(y)
names(Z)<-temp_names
if(cov_flag==1){
Z<-cbind(Z,cset)
}
main_effects = paste(names(Z),collapse="+")
form1<-as.formula(paste(names(relfit),"~",main_effects,sep=""))
dset2<-as.data.frame(cbind(relfit,Z))
rsmod2<-lm(form1,dset2)
BAsum<-Anova(rsmod2, type="III")
# Pick off p-values from double regression
# idx<-num_traits+2
# BApval<-matrix(rep(0.0, num_traits), ncol=num_traits)
# BAtstat<-matrix(rep(0.0, num_traits), ncol=num_traits)
# for(i in 1:num_traits){
# for(j in i:num_traits){
# if(i==j){
# BApval[1,i]<-BAsum$"Pr(>F)"[idx]
# BAtstat[1,i]<-BAsum$"F value"[idx]
# }
# idx<-idx+1
# }
# }
# Pick up all test stats
BAtstat<-BAsum$`F value`[2:(num_terms+1)]


cat("Performing permutation test of ALL canonical coefficients....May take a
    while...\n")
main_effects = paste(names(strait),collapse="+")
form1<-as.formula(paste("permfit~",main_effects,sep=""))
temp_names<-c("Z_1")
numc<-ncol(y)
for(i in 2:numc){
temp_names<-c(temp_names,paste("Z",i,sep="_"))
}
for (c in 1:num_perm){
  if((c%%piter)==0){
  cat("Iteration ",c," out of ",num_perm,"\n")
  }
  # Need to permute covariates (i.e., vars other than the x-regressors)
  # along with fitness measure
  if(cov_flag==1){
  permset<-as.data.frame(cbind(relfit,cset))
  permset2<-permset[order(sample(permset[,1])),]
  permfit<-permset2[,1]
  end_pt<-ncol(permset2)
  cset_perm<-permset2[,2:end_pt]
  strait<-as.data.frame(cbind(jstrait,cset_perm))
  main_effects = paste(names(strait),collapse="+")
  form1<-as.formula(paste("permfit~",main_effects,sep=""))
  }else{
  permfit<-sample(relfit[,1])
  }

  # Fit RSM model to permuted dataset
  dset2<-as.data.frame(cbind(permfit,strait))
  rsmodp<-lm(form1,dset2)
  gamma<-matrix(rep(0.0, num_traits*num_traits), nrow=num_traits)
  num_terms<-ncol(strait)
  index<-num_traits+2
  for(i in 1:num_traits){
  for(j in i:num_traits){
  if(i==j){
  gamma[i,j]<-2.0*rsmodp$coefficients[index]
  gamma[j,i]<-gamma[i,j]
  index<-index+1
  }else{
  gamma[i,j]<-rsmodp$coefficients[index]
  gamma[j,i]<-gamma[i,j]
  index<-index+1
  }
  }
  }
  # Compute test statistics from double regression method
  m<-eigen(gamma)$vectors
  y<-as.matrix(strait[,(1:num_traits)])%*%m
  for(i in 1:num_traits){
  for(j in i:num_traits){
  newterm<-y[,i]*y[,j]
  y<-cbind(y,newterm)
  }
  }
  Z<-as.data.frame(y)
  names(Z)<-temp_names
  if(cov_flag==1){
  Z<-cbind(Z,cset_perm)
  }
  main_eff = paste(names(Z),collapse="+")
  form2<-as.formula(paste("permfit~",main_eff,sep=""))
  dset2<-as.data.frame(cbind(permfit,Z))
  rsmod2<-lm(form2,dset2)
  BAsum<-Anova(rsmod2, type="III")
  p_tstat<-matrix(rep(0.0, num_terms), ncol=num_terms)
  # Pick off p -values from double regression
  # idx<-num_traits+2
  # p_tstat<-matrix(rep(0.0, num_traits), ncol=num_traits)
  # for(i in 1:num_traits){
  # for(j in i:num_traits){
  # if(i==j){
  # p_tstat[1,i]<-BAsum$"F value"[idx]
  # }
  # idx<-idx+1
  # }
  # }
  # Consider the p -values of all coefficients instead
  p_tstat<-BAsum$`F value`[2:(num_terms+1)]
  if(c==1){
  stat_track<-p_tstat
  }else{
  stat_track<-rbind(stat_track,p_tstat)
  }
}
size<-dim(stat_track)
cat("Finished with permutation testing....\n")
exceed<-matrix(rep(0.0,size[1]*size[2]), nrow=num_perm)
for(c in 1:size[1]){
for(j in 1:size[2]){
if(stat_track[c,j]>BAtstat[j]){
exceed[c,j]<-1.0
}
}
}
pvalues<-matrix(rep(0.0, size[2]), ncol=size[2])
for(c in 1:size[2]){
pvalues[1,c]<-mean(exceed[,c])
}
results<-rbind(can_coef, pvalues)
rownames(results)<-c("Coefficient","p-value")
print(results)
cat("Eigenvectors of Gamma\n")
eigvec<-as.data.frame(obs_m)
rownames(eigvec)<-names(traits)
print(t(eigvec))
```
